# Gene transfer agent production is a conserved feature across the *Caulobacterales*

**DOI:** 10.64898/2026.12.09.772651

**Authors:** David Zahrah, Jemal Ali, North Ediale, Kristina Ruiz, Nathan Thewedros, Andrew Barnett, Kevin Gozzi

## Abstract

Gene transfer agents (GTAs) are bacteriophage-like particles that mediate gene transfer in a bacterial population. Recently, GTA production has been observed in the model oligotrophic *α-proteobacterium Caulobacter crescentus*. Little is known about the conservation of regulation and function of GTA production among the diverse relatives of this well-studied organism, many of which are predicted to encode for GTAs. To investigate this, we identify and overexpress homologs of GTA-activating genes to observe GTA production in related *α-proteobacteria* harboring GTA-encoding loci. With a combination of cell viability assays and time-course microscopy, we find that lysis and lethality of GTA production to producer cells is conserved amongst the *Caulobacter* genus. We show that while the length of packaged DNA is well conserved, packaging content is biased and varies substantially among species. We found interplay between GTAs and other mobile elements, with GTAs preferentially packaging insertion sequences in multiple species. Using a chromosomal inversion strain, packaging preference can be altered to enrich typically depleted regions of packaging. We also show that GTA-mediated gene transfer only occurs between closely related species, indicating a narrow host range and potential for species specificity of transfer. This work provides evidence for broader conservation of GTA production within a subset of the *Caulobacterales*, while identifying the diversity of regulatory features and DNA packaging in related species. Further study may expand our understanding of the role GTAs play in the evolution and ecology of microbial communities.

**Importance:** The *α*-p*roteobacterium Caulobacter crescentus* is well-known as a model of bacterial dimorphism and cell cycle regulation. It was recently shown to produce gene transfer agents, virus-like entities which encapsulate random, defined-sized fragments of a host genome to facilitate horizontal gene transfer. While gene transfer agents are suspected to be widespread among *Caulobacter* species, little has been revealed about the functionality of this system in close relatives due to difficulties in activating their production in the laboratory. Leveraging conserved regulatory genes, we have established a strategy for inducing and studying otherwise dormant gene transfer agent systems. Our work reveals gene transfer agent functionality is well-conserved across the *Caulobacterales* lineage and advances future gene transfer agent discovery and study of how these viriforms modulate host-environment interactions.

## Introduction

Horizontal gene transfer (HGT) is a major driver of prokaryotic evolution. In most microbial communities, HGT enables direct exchange of genetic material between individuals, diversifying an asexually-reproducing population^1^. Microorganisms can adapt to environmental pressures by acquiring, or independently evolving, systems that enable HGT. In addition to the three major modes of transformation, conjugation, and transduction, HGT is carried out by gene transfer agents (GTAs)^2^. GTAs are “domesticated” bacteriophage-like particles which transfer fragments of bacterial or archaeal host genomes to neighboring cells^3^. Unlike phage and prophage elements, GTAs are non-infectious due to a reduced capsid head size which restricts the packaging of self-encoding DNA. Additionally, some necessary encoded elements are scattered across the chromosome instead of centralized to a biosynthetic cluster^4^. Both factors prevent a single GTA particle from packaging a contiguous piece of DNA fully encoding a functional GTA. Beyond their role in gene transfer, GTAs have been postulated to modulate biomass turnover in microbial communities, aid in evading predation, and facilitate the acquisition or repair of beneficial alleles among conspecifics^5,6^.

Since their initial discovery in the α*-*proteobacterium *Rhodobacter capsulatus*^7^, several GTA systems have been uncovered within^8,9^ and beyond the class^10–12^. Yet, the evolutionary pressures that have resulted in such broad conservation of GTAs remain a subject of great debate. As GTAs do not selfishly package their own genes, it is likely that most species have vertically inherited this system and that they have co-evolved with their hosts^13,14^. Further, assembling and propagating these viriforms^15^ is lethal to the GTA-producing cell, indicating that a community-wide benefit has contributed to the maintenance of GTAs across phyla, while also being prone to cheaters^16^. Nonetheless, evidence that GTAs are widespread across the α*-proteobacteria*, where over half of sequenced genomes possess GTAs^14^, implicates them as major drivers of evolution.

To date, few species have been tested for GTA production in the lab^17^. In some species, GTAs are naturally induced at low levels, enabling the investigation of their functionality without genetic modification^18^. In the recently discovered system of *Caulobacter crescentus*, however, GTA production is undetectable under laboratory conditions, obscuring the importance of the domesticated provirus to the well-studied dimorphic lifestyle of its host. *C. crescentus* belongs to an expansive clade presumed to be largely comprised of oligotrophs which share in its dimorphic lifestyle. Recent efforts to thoroughly characterize the *Caulobacterales* order have revealed the stark diversity in morphology^19^ and habitat^20^ which have confounded assumptions about the ubiquity of certain features even among close *Caulobacter* relatives. For instance, features responsible for the S-layer or canonical crescent-like shape of *C. crescentus* are not commonly found within the order^21^. Investigating the conservation of GTA production across the *Caulobacterales* may reveal the importance of the viriform to a bacterial order that is widespread in aquatic and terrestrial environments^22^.

Recently, it has been shown that the transcriptional activators GafY and GafZ are necessary for expression of the biosynthetic GTA cluster in *C. crescentus*^23^. Leveraging the cooccurrence of these direct GTA regulators with biosynthetic GTA clusters, we shed light on the conservation of this model of GTA production within the *Caulobacterales*. By overexpressing *gafYZ* in a panel of *Caulobacterales*, we have validated GTA production in distant *Caulobacter* relatives. We shed light on the conservation of previously established features of GTAs, notably, the lethality to producer cells and the length of packaged DNA. We reveal a diversity of phenotypes regarding regulation, lysis, and content of packaged host DNA and we investigate the functionality of GTA-driven cross-species HGT. Future studies can expand our understanding of the evolution and role of GTAs in nature.

## Results

### Identification of GTA systems across the α-*proteobacterial* class

GTA production in *C. crescentus* CB15N is controlled by the transcriptional activators GafY and GafZ, which are repressed by the GTA repressor RogA^23^. It was later shown that GTA cluster activation is driven through co-activation by GafY and integration host factor (IHF), along with transcription anti-termination mediated by GafZ^24^. Given that the bicistronic genes *gafYZ* are both necessary and sufficient for GTA expression, we searched for *gafY* and *gafZ* across *α*-*proteobacteria.* The activators *gafYZ* are fused into one protein, known as *gafA*, in the most well-studied GTA-producing species *Rhodobacter capsulatus*^25^. Previous studies have shown that putative *gafA* homologs were present in all contemporarily known *Rhodobacterales* genomes^25^, and that putative GTA biosynthetic clusters with corresponding *gafA*-like homologs were prevalent in the *Hyphomicrobiales*^17,26^. However, since the discovery of the GTA in *Caulobacter crescentus* CB15N (abbr. CB15N) and its analogous regulatory circuit, little has been revealed about the prevalence of GTA regulatory genes in the *Caulobacterales*. We honed our homology search for *gafYZ*, as either bicistronic or fused, *rogA* as a potential *Caulobacter*-like GTA repressor, the GTA repressor Rcc00280 found in *Rhodobacterales*, and 11 core GTA cluster genes across all complete and annotated *Caulobacterales* genomes. The search revealed a broad co-occurrence of *gafYZ* or *gafA* in GTA-containing genomes (328/345), while *rogA* weakly co-occurred, detected in 147 of the 345 GTA-containing genomes (Figure 1A). Rcc00280 was only found within the *Rhodobacterales* order, where it co-occurred with the GTA cluster and *gafA*. Our search also revealed that *gafY* and *gafZ* are commonly found both as two separate genes, fused into one gene, as in *gafA,* or as *gafZ* alone (Figure S1).

**Figure 1.**
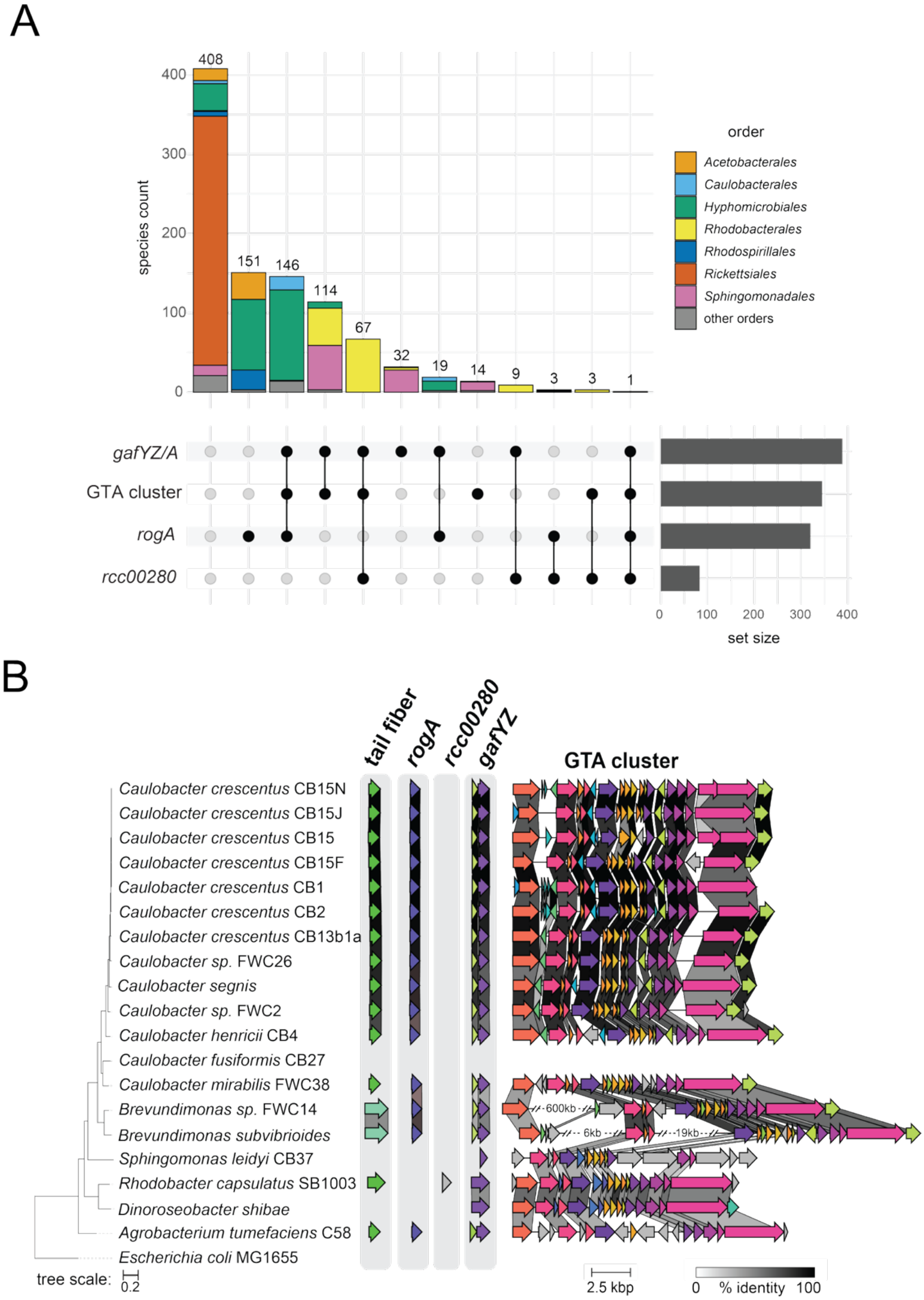
Identification of GTA systems across the α-*proteobacterial* class. (A) UpSet plot depicting co-occurrence of homologs of the known GTA activators *gafYZ/A*, the main structural GTA cluster, and the two repressors *rogA* and *rcc00280* across 967 complete α*-proteobacterial* genomes. Different combinations of regulators and the GTA cluster are indicated by the black dots, and each bar graph is color-coded by phylogenetic order. A total size of each set of regulators or GTA cluster is included on the right. (B) BLASTP homologs of the putative tail fiber (CCNA_02456), the GTA repressors *rogA* (CCNA_00080) and *rcc00280*, the GTA activators *gafYZ* (CCNA_01111 and CCNA_01112) and the main GTA cluster are shown on the right for each strain. Gray scale shading indicates percent identity between homologs of neighboring strains, with colors assigned to each gene homolog group. Maximum likelihood tree of *Caulobacterales* and other α-*proteobacterial* species, with the γ-*proteobacterium Escherichia coli* MG1655 as an outgroup, based on a concatenation of 27 ribosomal proteins (Left). Scale of tree is indicated.

### GTA-encoding genes and regulators are well-conserved across a panel of α-*proteobacteria*

With an understanding of the abundance of GTA regulatory systems in the α-*proteobacteria*, we investigated the conservation of GTA functionality by cloning select species’ *gafYZ* under inducible promoters in broad host-range, high copy number vectors^27^ and testing for GTA production. We searched a panel of 17 *α*-*proteobacterial* strains primarily composed of *Caulobacterales* originally enriched from freshwater, insect, and wastewater samples by JS Poindexter^28,29^ (Table 1) as well *Sphingomonas ledyi* CB37 and *Agrobacterium tumefaciens* C58. For comparison in our bioinformatic searches, we also included *Rhodobacter capsulatus* and *Dinoroseobacter shibae* as well-characterized Type I GTA systems with their putative tail fiber, *rogA*, *gafA* and GTA cluster homologs and *Escherichia coli* MG1655 as an outgroup. To track the conserved and divergent elements of GTA production across the laboratory *Caulobacter* strain CB15N, we included derivatives CB15F, CB15J, and CB1 in addition to the ancestral isolate CB15, which lacks an ∼26 kbp region containing a mobile element present in CB15N^29^.

**Table 1.** Representative panel of examined *Caulobacterales* and *α-proteobacterial* isolates.

| **Order** | **Species** | **Identifier** |
|---|---|---|
| *Caulobacterales* | *Caulobacter crescentus* | CB15N |
| *Caulobacterales* | *Caulobacter crescentus* | CB15J |
| *Caulobacterales* | *Caulobacter crescentus* | CB15 |
| *Caulobacterales* | *Caulobacter crescentus* | CB15F |
| *Caulobacterales* | *Caulobacter crescentus* | CB1 |
| *Caulobacterales* | *Caulobacter crescentus* | CB2 |
| *Caulobacterales* | *Caulobacter crescentus* | CB13b1a |
| *Caulobacterales* | *Caulobacter sp.* | FWC26 |
| *Caulobacterales* | *Caulobacter segnis* | *C. segnis* |
| *Caulobacterales* | *Caulobacter sp.* | FWC2 |
| *Caulobacterales* | *Caulobacter henricii* | CB4 |
| *Caulobacterales* | *Caulobacter fusiformis* | CB27 |
| *Caulobacterales* | *Caulobacter mirabilis* | FWC38 |
| *Caulobacterales* | *Brevundimonas sp.* | FWC14 |
| *Caulobacterales* | *Brevundimonas subvibrioides* | *B. subv.* |
| *Hyphomicrobiales* | *Agrobacterium tumefaciens* | C58 |
| *Sphingomonadales* | *Sphingomonas leidyi* | CB37 |

Across the 17 strain panel, 16 strains contained homologs of the known CcGTA/RcGTA main GTA cluster (Figure 1B). The tail fiber (15/17), *rogA* (15/17) and *gafYZ* (15/17 bicistronic, 0/17 fused, and 1/17 orphan *gafZ* fragment) were also highly represented across the panel. While no known decorative head proteins have been identified in CcGTA, we found putative RcGTA head base homologs in two *Brevundimonas* species, FWC14 and *B. subv.*, in addition to downstream annotated phage minor tail proteins located proximal to the GTA cluster (data not shown). Further, in *B. subv.* and FWC14, homologs of the large terminase protein were found distal to the core GTA cluster (Figure 1B). Pairwise comparison of the GTA cluster indicated close homology between closely related strains, as was expected from a vertical inheritance model of relatedness between the GTA systems (Figure S2). Despite this pattern, one strain in our panel, CB27, lacked homologs to all screened GTA regulatory and structural genes. Whether processive mutations or a one-step genome reduction event resulted in the sudden loss of the scattered GTA elements is unclear. A manual search of CB27 revealed the presence of an unrelated prophagewith no significant similarity to GTA clusters of close relatives. Overall, our bioinformatic searches revealed that essential GTA-encoding genes within the clade representative of the *Caulobacterales* were well conserved, implying regulation and production of GTA particles in the order may occur in a similar manner to CB15N.

To test whether each species can produce GTAs, we cloned high-copy plasmids encoding each strain’s native *gafYZ* genes under control of a xylose-inducible promoter. We successfully generated *gafYZ*-overexpression strains in 9 of the 16 GTA-containing strains. We were unable to generate *gafYZ* overexpression strains from FWC2, CB4, FWC38, FWC14, *B. subv.*, C58, or CB37. Successful transformation of plasmids harboring a copy of these strains’ *gafYZ* into CB15N lacking a native *gafYZ* indicated that the strain construction failures were not due to poor plasmid preparation quality (Figure S3A). Rather, based on successfully constructing strains bearing empty and GFP-overexpressing control vectors, we suspected that the inability to transform these strains with the *gafYZ* overexpression vectors was due to lethality from leaky *gafYZ* expression and subsequent lethal GTA activation in successful transformants, even under maximally repressing conditions (Figure S3B). To test this, we measured GFP expression from strains bearing the P*<u>_xyl_</u>*-*gfp* constructs and found elevated expression in *B. subv.* and CB37 in the absence of xylose, suggestive of leaky control of the xylose promoter (Figure S4). As an alternative approach, we cloned each species’ *gafYZ* with their native *gafY* promoter onto low– and high-copy vectors to increase copy number and potentially drive GTA production, a strategy previously shown in *R. capsulatus*^26^. Despite strain construction difficulty for the high-copy vectors in FWC2, CB4 and CB37, both the resulting low-copy and high-copy plasmid-borne *gafYZ* constructs demonstrated little to no changes in colony forming units and no GTA production in stationary phase cultures (Figure S5A-B). Given the inability to produce GTAs in these strains, we next analyzed each species’ *gafY* regulatory sequences. Comparison of the GafY amino acid sequence (Figure S6A) and the *gafY* promoter regions (Figure S6B) revealed a large decrease in % identity and changes in predicted promoter binding elements in the unsuccessful species, compared to CB15N. Overall, despite the presence of encoded GTA regulators, sensitivity to low-level expression of the GTA activators and/or alternative regulation strategies may explain the inability to induce GTAs in some *Caulobacterales*.

### Induction of GTA activators is lethal across species

To probe for GTA-dependent lethality, we performed colony forming unit (CFU) assays of each *gafYZ*-overexpressing strain (Figure 2A). In CB15N, GTA-producing cells exhibit roughly 10,000-fold killing when constitutively overexpressing *gafYZ* on solid medium and require both *gafY* and *gafZ* to be expressed (Figure S7). Across our panel, all strains bearing a native *gafYZ* overexpression plasmid showed severely reduced viability in inducing conditions (∼ 10^1^ – 10^4^ CFU/mL) while maintaining high viability in repressing conditions (∼ 10^8^ CFU/mL), with no difference for the empty vector control strains. By comparing all conditions, we observed strong *gafYZ*-dependent killing ranging from ∼10^-4^ to 10^-6^ loss of viability. This observation is consistent with a model that native *gafYZ* homologs are sufficient to induce lethal GTA production across the tested *Caulobacteraceae*.

**Figure 2.**
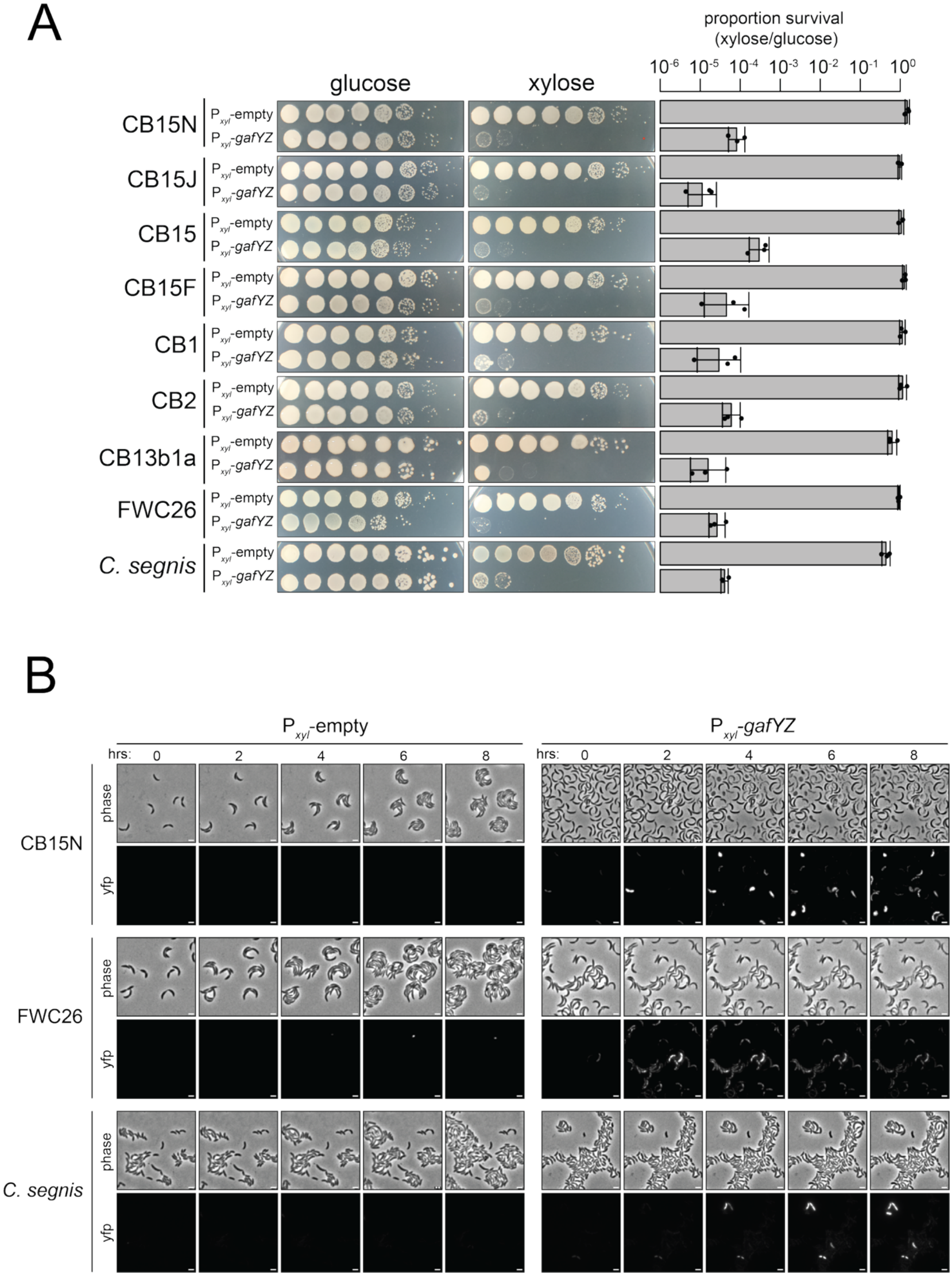
Overexpression of GTA activators is lethal across species. (A) Survival of cells bearing a high-copy overexpression plasmid containing the xylose promoter driving either native *gafYZ* or nothing (empty). Cells were spotted on PYE agar plates containing 0.3% xylose for induction or 0.2% glucose for repression. Quantification of CFUs was performed on triplicate plates (n = 3) and displayed via bar plots with mean and standard deviation of log-transformed data indicated. (B) Micrograph timepoints of strains bearing P*_xyl_*-*gafYZ* or P*_xyl_*-empty during 8 hr timecourses of GTA induction on 1% agarose in spent medium pads containing either 0.3% xylose (induction) or 0.2% glucose (repression) and SYBR Gold to stain for DNA in lysed cells. Scale bar = 2 µm.

Lysis of GTA-producing cells in a population is a conserved feature across GTA systems^23,30,31^. To monitor morphological changes during GTA production, we visualized single-cell responses to *gafYZ* overexpression with time-lapse microscopy, tracking growth over 8 hours while staining with a membrane-impermeable fluorescent DNA-binding dye to indicate lysis. Representative strains were grown into stationary phase in liquid PYE supplemented with 0.2% glucose to prevent leaky expression and subsequently inoculated on spent-medium agarose pads containing inducer (xylose). CB15N exhibited a robust response to induction, with widespread cessation of growth followed by lysis observed under *gafYZ* overexpression compared to growth in an empty vector control (Figure 2B, Videos S1 and S2). Variable responses were observed, including rapid cell contraction, a switch to phase-light appearance indicative of lysis (ghost cells), and circularization. FWC26 demonstrated a similar phenotype as CB15N, without any noticeable circularization prior to lysis (Figure 2B, Videos S3 and S4). *C. segnis* also showed a cessation of growth, with no observed circularization and limited to no ghost cell formation, and fewer SYBR-gold positive lysed cells (Figure 2B, Videos S5 and S6). Across the representative species, GTA-dependent lysis was conserved, while the intensity and degree varied.

### GTA activation leads to packaging of ∼8 kbp dsDNA

Previous studies have tracked GTA production in CB15N by visualizing an approximately ∼8 kbp band after gel electrophoresis of total DNA content from stationary phase culture^23^. The GTA band is composed of heterogeneous genomic DNA (gDNA) packaged into GTAs of producer cells. To test whether GTAs package gDNA in a similar manner across the *Caulobacterales*, we induced *gafYZ*-overexpression in stationary phase cultures of each strain, harvesting gDNA at zero and three hours post induction. We observed a GTA band in all 9 strains only when *gafYZ* was overexpressed (Figure 3). We found that the ∼8 kbp size of DNA packaged into GTA particles was conserved across all tested strains. Unlike the other eight strains, FWC26 consistently produced a diminished gDNA band and smearing alongside a GTA band, suggesting potential degradation of unpackaged DNA. Consistent with CB15N, where GTA production is minimal under standard laboratory conditions, all strains bearing the empty vector or P_xyl_-*gafYZ* strains without inducer showed no GTA band formation, suggesting that GTA production is undetectable in uninduced cells.

**Figure 3.**
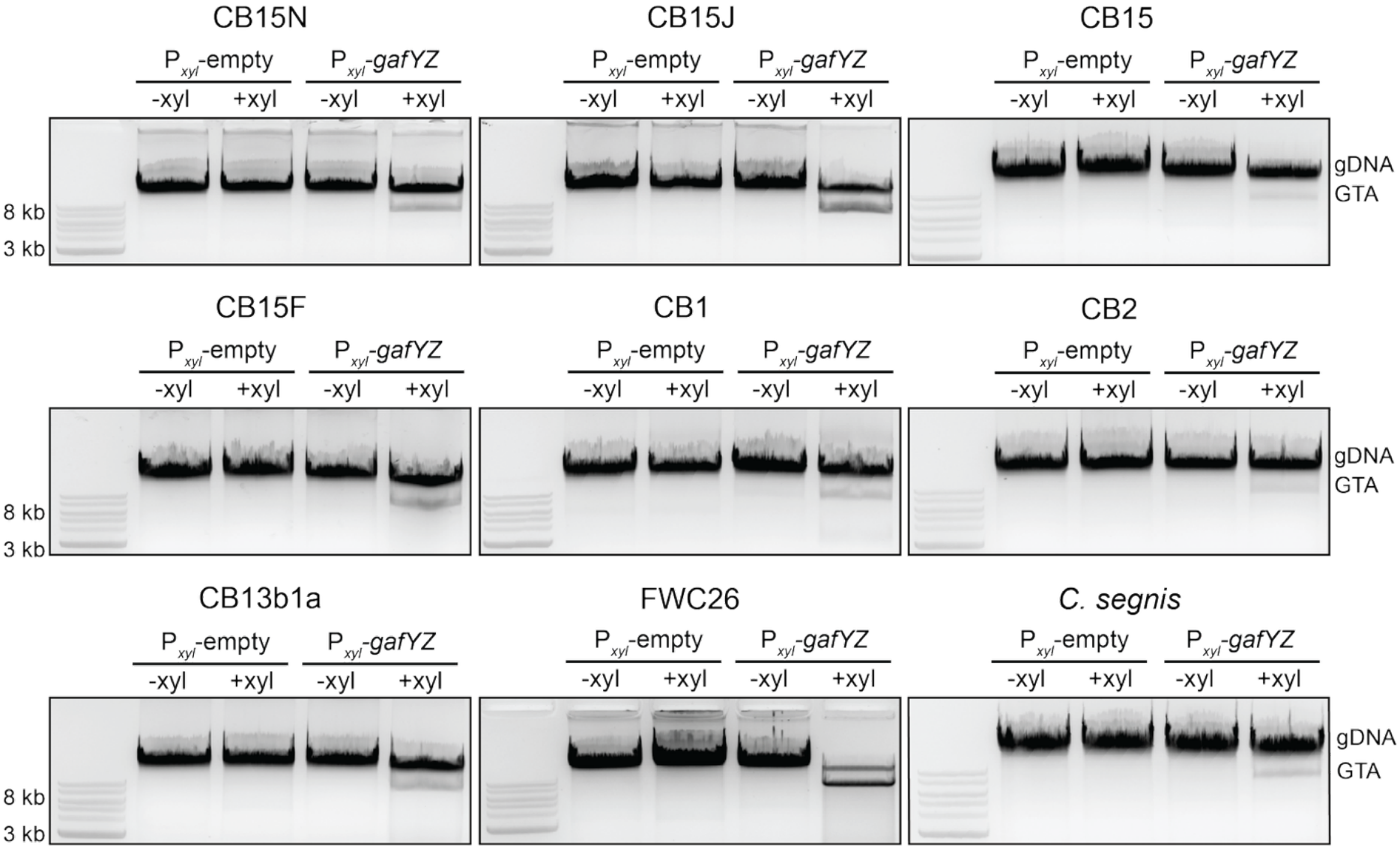
GTA activation leads to packaging of ∼8kbp DNA. Gel electrophoresis of total DNA extractions showing genomic DNA (gDNA) and GTA-packaged DNA from all ten strains tested. For each gel, the first lane contains a 1 kb Plus DNA ladder, followed by two lanes of DNA from strains harboring an empty vector (P*_xyl_*-empty) with or without xylose induction. The final two lanes contain DNA from strains expressing *gafYZ* (P*_xyl_*-*gafYZ*) with or without xylose induction. A thick, high–molecular weight gDNA band appears near the top of the gel, whereas the GTA DNA migrates close to the 8 kb marker and appears as a faint band.

### GTA packaging is non-random and varies widely in closely related species

GTA systems across bacteria and archaea vary in which genomic regions are packaged into assembled capsids. With a collection of GTA-producing *Caulobacter* species, we tested whether packaging preference is maintained at relatively low evolutionary distances across a genus. We analyzed GTA DNA across our panel by extracting total DNA content and sequencing gel-extracted ∼8 kbp bands from induced cells, mapping short-read sequences to a reference genome assembly, alongside control gDNA coverage (Figure 4A). Normalization of GTA-packaged DNA sequencing depth to gDNA depth generates a packaging profile of GTA production (Figure 4B).

**Figure 4.**
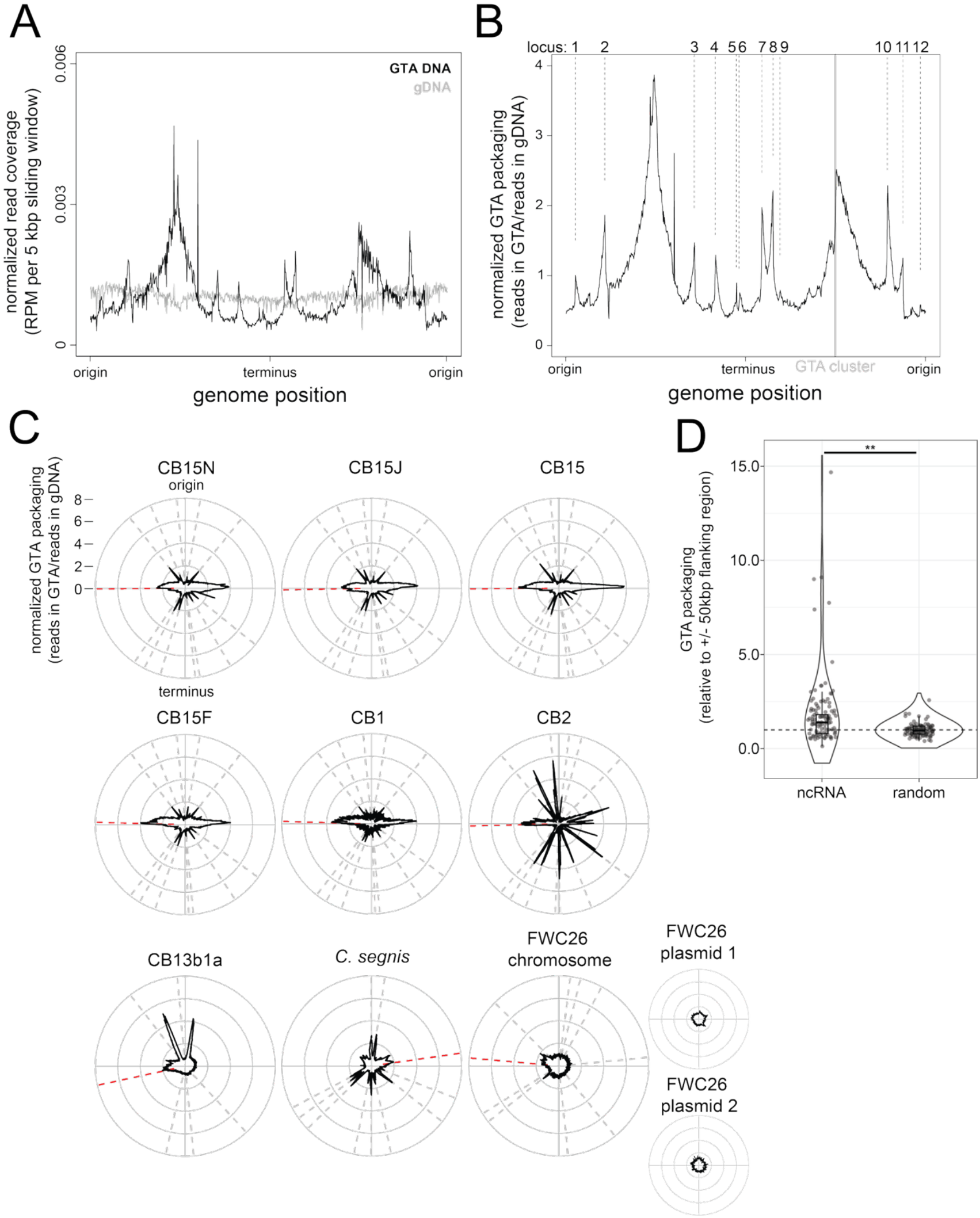
GTA packaging is non-random and varies widely in closely related species. (A) Normalized read coverage of short-read sequencing of gel-extracted GTA DNA (black) and gDNA (gray) mapped to the CB15N genome, as an example. Each data point represents a sliding window of 5 kbp. (B) GTA packaging coverage relative to gDNA coverage of each 5 kbp sliding window shown across CB15N genome. Position of detected conserved insertion sequences are indicated with circles, with locus numbering above. The location of the GTA cluster is annotated with a solid vertical grey line. (C) GTA packaging, normalized relative to gDNA coverage, for each *gafYZ*-overexpressing strain is indicated on polar plots. Genome position is displayed as the angle and packaging as the radius. Position of conserved insertion sequences are indicated with circles. The position of the GTA cluster is annotated with a dashed vertical grey line. (D) GTA packaging of the 60 detected insertion sequences from the species panel (not including very closely related CB15, CB15J, CB15F and CB13b1a) relative to the average packaging of the local flanking region (from 50 kbp downstream to 50 kbp upstream). Random 1 kbp regions on each genome were taken as controls for comparison. Wilcoxon rank sum test, one-sided was performed to compare non-normal distributions of packaging; ** p-value <0.01.

While all strains exhibited non-random patterning in GTA DNA packaging, as seen in *C. crescentus* CB15N, the magnitude and spacing of troughs and peaks of packaging varied across the panel. Each packaging profile was plotted on a polar plot to represent the circularity of the chromosomes, allowing emphasis of any positional symmetry of packaging (Figure 4C). We saw very little deviation from the packaging pattern of CB15N among very closely related strains (CB15J, CB15, CB15F and CB1), indicating that the phenotypic changes incurred over generations of lab domestication are likely not involved in the GTA packaging bias. Cross species comparison of packaging plots found that both an existing ∼26 kbp mobile element present at ∼0.47 Mbp in CB15N that is absent in CB15, as well as a ∼94 kbp insertion in CB1 absent in CB15N did not significantly shift packaging of other neighboring peaks (Figure S8). This result suggests local DNA sequences are the major driver of packaging, and that large indels, despite altering relative positions of genomic regions, do not significantly impact the packaging of distal regions.

In CB13b1a, the major packaging peaks shift closer to the origin on each arm of the chromosome while maintaining some symmetry of distance from the origin, suggesting potential chromosome arm cohesion, rather than specific location across the arms, may be a driver of packaging. Packaging of CB2’s genome is intermittent, with various robust peaks of similar amplitudes found at several regions around the chromosome and symmetry of major packaging peaks located near mid-arm, as in CB15N. GTAs produced by FWC26 showed little preferential packaging, with a slight enrichment at the GTA cluster and two other loci. In *C. segnis*, the most distant GTA-producing *Caulobacter* species in our panel, both the origin and terminus are enriched in packaging, with large peaks also spread across the chromosome. Overall, we found packaging patterns were consistent when comparing very closely related strains (CB15/CB15F/CB15N/CB15J/CB1), with significant variation across the *Caulobacter* genus.

As seen previously in CB15N^23^, GTAs consistently packaged several narrow peaks amongst two broad major peaks (Figure 4B). Within many of the small peaks, we observed a central palindromic region flanked by small inverted repeats, reminiscent of insertion sequences (Figure 4B, dashed lines). Insertion sequences are small transposable elements that are abundant throughout bacterial genomes^34,35^. Comparing normalized GTA packaging of insertion sequences to local flanking regions, we observed a significant enrichment of packaging at insertion sequences across each of the tested species (Figure 4B-C). By analyzing previously published *gafYZ* overexpression RNA-seq and α-GafY ChIP-seq data in CB15N, we found co-occurring GafY-binding and high transcription at each of the 12 GTA-packaged small peaks across the CB15N genome (Figure 5). We were unable to identify sensible open reading frames within the transcripts, suggesting these may be non-coding RNAs. Multiple sequence alignment of a core 19-bp region with 500 bp flanking regions identified an approximate 300 bp well conserved region in CB15N (data not shown). Whether the insertion sequences promote increased packaging or they originally inserted in already highly-packaged genomic regions remains to be determined.

**Figure 5.**
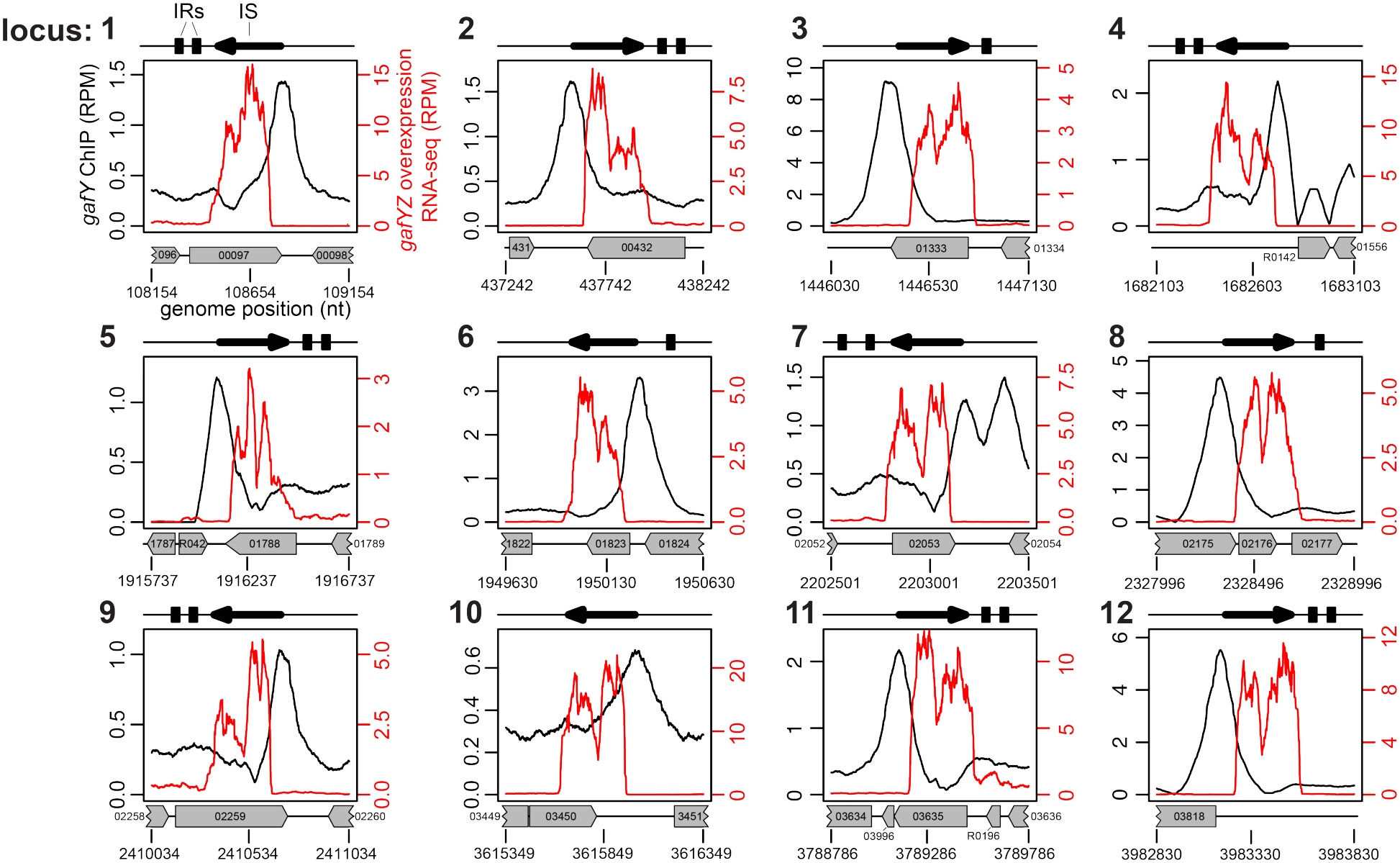
Loci at the center of packaging peaks contain highly expressed transcripts. Analysis of prior *gafYZ* overexpression RNA-seq (red, GSM5589711) and α-GafY ChIP-seq (black, GSM5589681) data in CB15N at each of the 12 identified conserved insertion sequence sites. Per-nucleotide counts were normalized per million total reads (RPM). Y-axes are scaled to accommodate maximum of each trace. Predicted annotation of genes of associated regions are shown below each trace.

### Genome accessibility drives GTA packaging in *Caulobacter*

Across each of the CB15 derivative strains, the origin and terminus are lowly packaged while the mid-arm positions of the chromosome are symmetrically highly packaged (Figure 4C). Large scale chromosome dynamics may provide an explanation, with the origin and terminus being less accessible regions of the genome^32^ and chromosomal arm cohesion aligning the mid arm positions in CB15N^33^. To test whether genome accessibility is driving GTA packaging, we sought to increase accessibility of the origin using a chromosomal inversion CB15N strain bearing an ∼427 kbp inversion (Flip 1-5, between positions 3,611,123 and 4,038,432)^37^. The inversion disrupts loading of the SMC complex at the origin via introduced converging transcription, leading to an enlarged loop of DNA on the opposite side of the origin and less inter-arm cohesion. GTAs produced from the inversion strain demonstrate low packaging of the inversion region of the chromosome as expected, but significantly (∼3-5 fold) more packaging of the opposite side of the origin, while decreasing packaging of the ∼1.0 Mbp arm (Figure 6A-B). This suggests that general genome accessibility and chromosome dynamics play a significant role in packaging preference.

**Figure 6.**
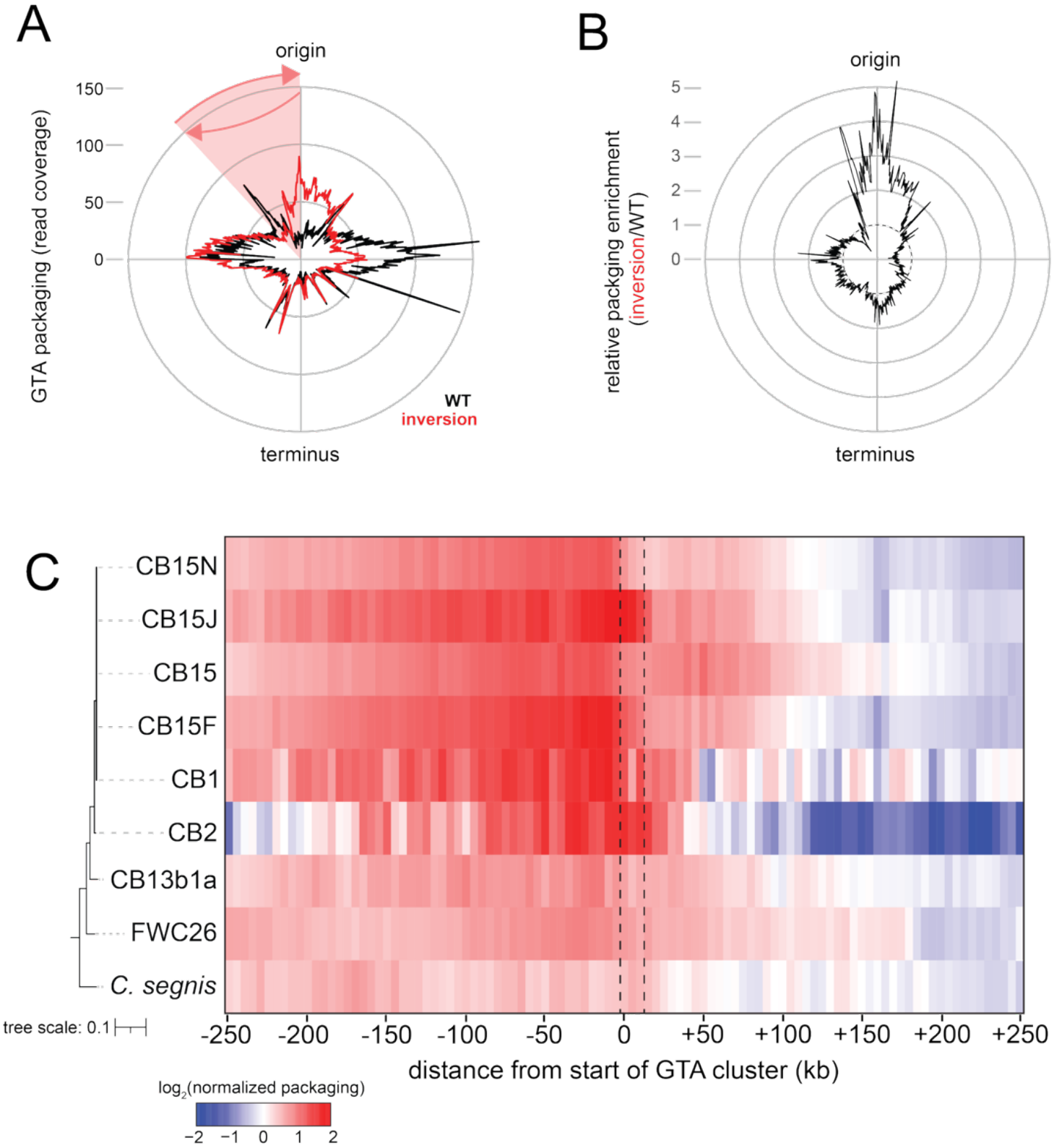
*Caulobacter* GTAs have a general packaging bias. (A) GTA packaging in WT (black) and a strain bearing a ∼427 kbp chromosomal inversion (red), displayed on polar plots. Genome position is displayed as the angle and GTA packaging as the radius. Position of the inversion is indicated by the shaded wedge and arrows. (B) Relative GTA packaging enrichment comparing packaging in the inversion strain versus WT. (C) Heatmap indicating the normalized packaging of each 5 kbp window surrounding the GTA cluster in each species. Rows are clustered based on the species tree from Figure 1. Dashed lines indicate the start and end of the encoding GTA cluster.

GTAs, unlike bacteriophages, do not preferentially package their own encoding DNA, likely due to transcriptional occlusion from high expression of GTA genes^4^. Across our panel, we examined packaging around the encoding GTA cluster. Normalized to the average packaging around the genome, we observed elevated packaging 5’ upstream and including the GTA cluster in most species (Figure 6C). Conversely, we saw a drop in relative packaging downstream within ∼100 kbp of the end of the GTA encoding cluster in most strains. CB2 and CB15J demonstrated high packaging of the entire GTA cluster compared to the surrounding region, while *C. segnis* showed a flat packaging preference at and around the GTA cluster, with limited to no enrichment or depletion.

The gene content of the highly-packaged regions of DNA could shed light on GTA function. However, analysis of gene categories in highly-packaged regions across our species panel failed to identify any consistent patterns (data not shown). We next sought to determine whether the nucleotide content varied across packaged loci, as seen in other species^36^ (Figure S9). Across each 5 kbp sliding window, we calculated relative GTA packaging as a function of GC content. In each of the 9 species, we found a weak positive correlation between GC content and packaging, however the variability of packaging at any given % GC is greater than the average change in packaging from lowest to highest % GC, suggesting other factors may be at play beyond GC content.

### *Caulobacter* GTAs have a narrow gene transfer range

Given the diversity in GTA packaging, we next sought to determine if GTA systems were cross-compatible. The potential for transfer across taxa would be intriguing considering the phenotypic diversity of surface-associated structures and proteins even within the *Caulobacterales* strains tested, such as presence or lack of a proteinaceous S-layer, hyperpiliated mutants, and variable prostheca positions^19,38,39^. The shared ancestry and high rate of gene transfer among *α-proteobacteria* also implicates GTAs as major drivers of cross-species prokaryotic evolution^40,41^, with RcGTAs transferring host genes to species beyond the *Rhizobiales* order^42^. As an initial pilot of cross-species transfer, we carried out co-culture assays between a tetracycline resistance (*tet^R^*)-marked CB15 GTA-producing donor strain with empty-vector containing recipient strains. We observed consistent transfer between CB15 and the other closely-related strains (CB15F, CB15N, CB15J, CB1 and CB15 itself) while no measurable transfer was observed to the remainder of the species panel (Figure 7). This provides the first evidence of strain-specificity of GTA transfer within *Caulobacterales*.

**Figure 7.**
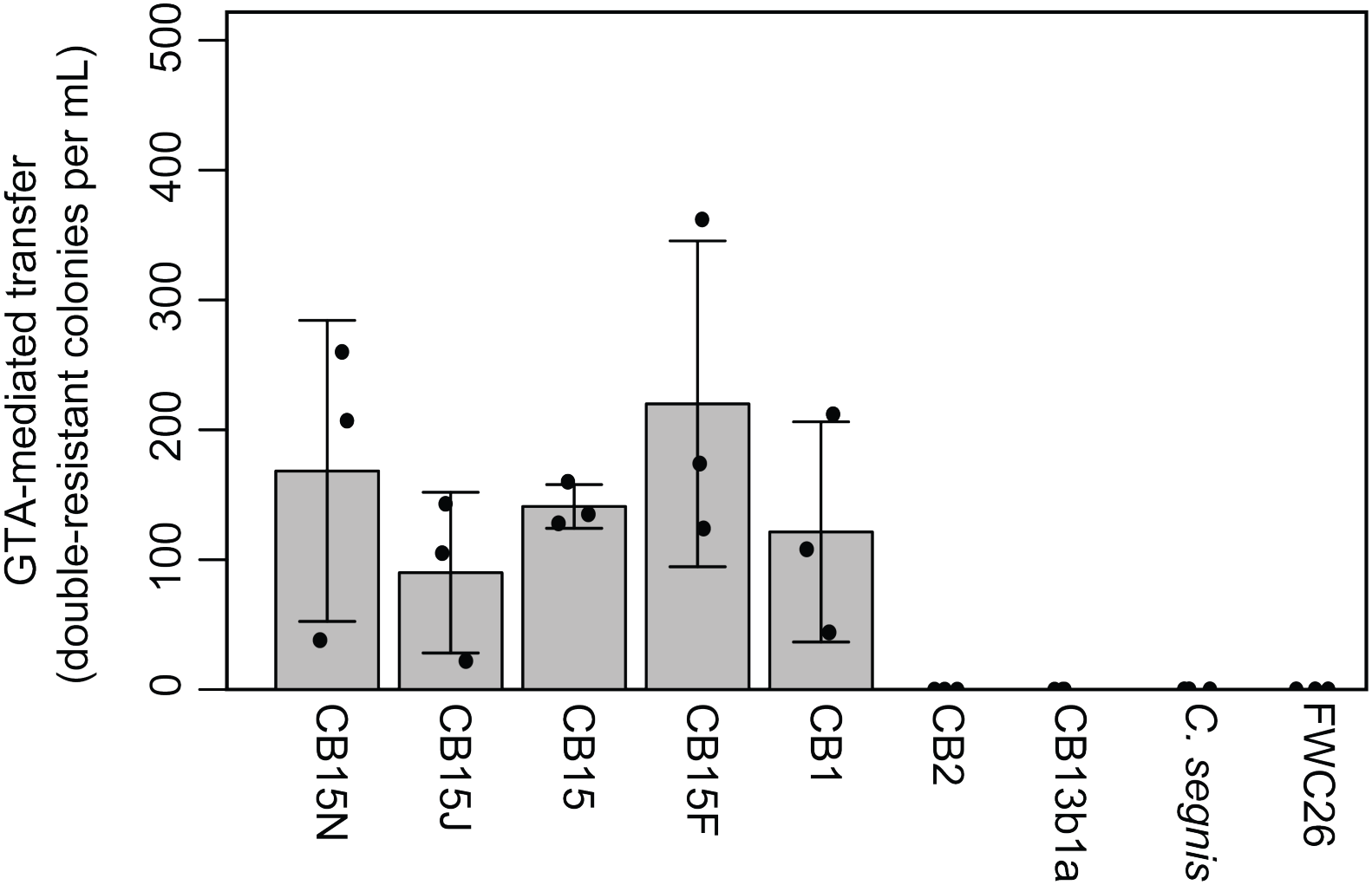
GTAs produced by CB15 exhibit a narrow host range. Rates of transfer between a donor *gafYZ*-overexpressing CB15 bearing a chromosomal *tet^R^* marker and each recipient strain. Counts of double-resistant transferants per mL across three replicates (n = 3).

## Discussion

Gene transfer agents have evolved convergently several times across bacteria and archaea. Based on the few known GTA systems, bioinformatic predictions suggest that thousands of bacterial species may possess GTA systems. Our work reveals the propensity of a bacterial genus to encode and produce GTAs. Due to the difficulty of discerning GTAs from prophage elements and dormant nature of GTAs, the field has been limited to a handful of experimentally validated GTA producing species. With this work exploring the capability of closely-related *Caulobacterales* to produce GTAs, we have begun to understand the conservation and variability of key GTA features. Co-occurrence of the GTA regulators *gafYZ* with the GTA gene cluster supports *gafY* and *gafZ* as conserved core GTA regulators likely present in a Type I GTA-containing α-*proteobacterial* common ancestor. Weaker co-occurrence of RogA with the GTA cluster is in line with alternative upstream regulator factors controlling GTA expression across different species. While other GTA systems have arisen in the α-*proteobacteria*, such as *Bartonella*’s BaGTA^43^, the wide conservation of the Rc/CcGTA regulatory system serves as a foundation for future studies understanding co-evolution of the GTA system with host machinery.

Across all tested species, GTA production was a robustly lethal process, leading to cell lysis and loss of viability. The length of GTA-packaged DNA was consistent, potentially due to similar physical constraints of the particle head size. Each species packaged less than half of total genomic DNA into GTA particles (Figure 3), suggesting there may be additional regulators or environmental factors that can further drive GTAs to fully package the genome. The genomic location of highly packaged DNA varied substantially with some consistent preferences, such as increased packaging of DNA around the encoding GTA cluster (Figure 6C) and decreased packaging at less accessible genomic regions (Figure 6AB). Notably, we were able to increase GTA packaging preference at normally depleted regions by increasing local chromosomal accessibility. The number, spacing and magnitude of packaging peaks across the genome were highly variable. Consistent with our initial observation in CB15N peaks, the enrichment of packaging around insertion sequences across our species suggests there may be interplay between mobile elements and GTAs (Figures 4C-D, 5), although this trend was not observed in all species tested. It remains unknown whether GTAs have a preference to package regions of DNA that are prone to insertion sequences or that insertion sequences and their associated transcripts directly enrich packaging.

Despite extensive searching, we have not found any sequence specificity among the highest packaged DNA. The *Caulobacter* GTA cluster encodes for one large terminase (TerL) but lacks a small terminase postulated to provide sequence specificity for initiation of packaging^4,14,44^. A model of “headful” packaging for GTAs would suggest that the first packaging event could have specificity, but processive packaging events may lack specificity, as seen in phage using *pac* sites^45^. Specificity for certain sites in the genome may be driven by an undetermined endonuclease that, upon cleaving, frees up DSB ends that the terminase may non-specifically bind and package. Although no motif enrichment was detected, there was a positive correlation between % GC content and packaging, which had been seen previously in the *Rhodobacterales Dinoroseobacter shibae* GTA^36^. This correlation could derive from an inhibition of packaging at low GC content regions, such as at the structurally occluded origin and terminus regions in *Caulobacter*^46^, or other structural constraints involving DNA structure and supercoiling arising from GC content.

Generating a panel of closely related species each encoding a functional GTA system allows for testing models for species specificity of GTA-mediated gene transfer. There likely is selection for GTAs to not recognize a broad range of recipients, as decreased specificity may allow for cheaters to receive the benefit of GTAs without the cost of production. However, in cases where the GTA systems are ancestrally related through vertical inheritance, we wonder if there are rules discerning specifies-specificity of GTAs. Promiscuity of GTA host recognition would support models that posit GTAs may be a sexual recombination-like measure to counteract Muller’s Ratchet^47^. Within our panel, we tested GTA transfer into potential hosts with a range of phenotypes^32–34^. Our results point to a relatively narrow host range as transfer was restricted to derivates of a common domesticated laboratory strain, with no detectable transfer across species or subspecies. While this result was suggestive of some species-specificity of transfer, several possibilities may restrict GTA transfer besides proper receptor-GTA specificity. These include incompatibility between the different *Caulobacter* isolates, given the contact-dependent killing mechanisms observed in *Caulobacter crescentus*^48^ or recombination-dependent constraints, such as lack of flanking homology or restriction systems that degrade “non-self” foreign DNA^49^. Additionally, transfer rates are relatively low, ranging around 10^2^ colonies per mL, meaning the limit of detection would only allow us to resolve a 100-fold drop in transfer efficiency. Further experimentation may shed light on which factors play the largest role in restricting GTA-mediated transfer across species.

While this study serves as an important step to begin answering keys questions in GTA biology, there remain major knowledge gaps surrounding the conservation of regulation, lethality, packaging, and function of GTA production in *Caulobacter* relatives. Our inability to generate strains in several tested species indicates that overexpression vectors likely have enough leaky expression under repressing conditions to trigger GTA induction. Given that *gafYZ* (and the fused homolog *gafA*) can auto-regulate^24^, positive feedback on each strain’s chromosomal *gafYZ* copy may be sufficient to commit cells to lethal GTA production, selecting against proper transformants during strain construction. Using alternative promoter systems or reducing copy-number of *gafYZ* overexpression constructs may overcome this hurdle in the future. It is interesting to note that lethality observed in the only *Sphingomonas* tested, CB37, implies functionality of its truncated DUF6456 domain-containing *gafZ* fragment, which falls under a subset of ∼150 amino acid long orphan GafZ regulators lacking an associated GafY (Figure S1). Beyond strain construction difficulties, several variables, such as medium components (e.g. phosphate concentrations^50^), growth conditions, or additional unknown regulators may also alter a strain’s propensity for GTA production in the laboratory. Extending this work to analogous GTA systems genetically unrelated to RcGTA/CcGTA continues to remain a major hurdle in understanding the role and prevalence of GTAs at large^17^.

GTA-producing species have been discovered over the years through a combination of co-culturing experiments, unguided screens, and happenstance, with naturally robust GTA producers leading the research. Here, we highlight a directed approach that applies our understanding of GTA regulation to uncover GTA-producing species, especially effective for systems where GTAs may lie dormant. Our work validates bioinformatic predictions and uncovers closely related systems within *Caulobacterales*, allowing a substantial expansion of our repertoire of GTA-producing strains that may serve as a foundation to track the evolution and function of GTAs.

## Resource Availability

### Lead contact

Further information or request for resources should be forwarded to the lead contact, Kevin Gozzi.

## Materials availability

All unique/stable reagents generated in this study are available from the lead contact without restriction.

## Data and code availability

All data reported in this paper will be shared by the lead contact upon request. DNA sequencing raw and processed data is deposited at NCBI GEO with accession number GSE338823 and will be available upon publication of the manuscript.

## Acknowledgements

We thank Andrew Murray, Michael T. Laub, Tung Le, and members of the Rowland Institute at Harvard for critical discussions. We thank Rosy Hosking at the Rowland Institute for assistance in editing the manuscript. We thank Chris Stokes, Alan Stern, staff of the Rowland Institute and Kevin Woods at Harvard University for technical support. We thank Michael T. Laub and Clay Fuqua for generous strain sharing. The authors also thank all members of the Gozzi Lab for their feedback on the project. K.G. is supported by the Rowland Institute at Harvard as a Rowland Fellow.

## Author Contributions

Conceptualization, D.Z. and K.G.; Methodology, D.Z., J.A., N.E. and K.G.; Investigation, D.Z., J.A., N.E., K.R, N.T. and A.B.; Writing and Editing, D.Z., J.A., and K.G.; Supervision, K.G.

## Supplemental Information

Document S1 contains Figures S1-5, Table S1-3, and supplemental references.

Video S1. Timelapse of GTA production in CB15N P*_xyl_*-*gafYZ*^CB15N^, related to Figure 3.

Video S2. Timelapse of CB15N P*_xyl_*-empty, related to Figure 3.

Video S3. Timelapse of GTA production in FWC26 P*_xyl_*-*gafYZ*^FWC^^26^, related to Figure 3.

Video S4. Timelapse of FWC26 P*_xyl_*-empty, related to Figure 3.

Video S5. Timelapse of GTA production in CB2 P*_xyl_*-*gafYZ*^CB2^, related to Figure 3.

Video S6. Timelapse of CB2 P*_xyl_*-empty, related to Figure 3.

## Materials and Methods

Strains and plasmids in this study are included in the Supplemental Table S1 and S2. DNA oligonucleotides used in the cloning of plasmids are included in Supplemental Table S3. All plasmids were cloned into chemically-competent DH5α cells, and resulting clones were verified by sequencing with Plasmidsaurus.

## PCR conditions

Given the high GC ratio across the species panel, PCR was performed using Phusion HF DNA polymerase and 5X Phusion GC Reaction Buffer (NEB). Each 50 μl reaction contained the following components: 10 μl 3M betaine monohydrate (Sigma), 10 μl 5x GC Buffer, 4 μl dNTPs (2.5 mM each), 5 μl of a 10 μM mix of forward and reverse primers, 1 μl DMSO, 0.5 μl Phusion polymerase, 50 ng template, and nuclease-free water up to 50 μl. Cycling (two-step) was performed as follows: 98°C for 30 s, 32 cycles of (98°C for 10 s then 72°C for 30 s/kbp), then 72°C for 5 min. PCR products were cleaned with the Zymo Clean and Concentrator kit. Fusion PCR was performed as above with 50 ng of the largest PCR fragment and equimolar amounts of the smaller fragments, as well as an additional 60°C annealing step for 20 s. Products were then cloned using either restriction cloning or Gibson assembly.

## Plasmids

To generate pBXMCS-2::P_xyl_-*gafYZ*^CB2^, *gafYZ* from *C. crescentus* CB2 was PCR amplified with primers oNT005 and oNT006, with CB2 gDNA as template. The amplicon was PCR purified and digested with NdeI and SacI and ligated into pBXMCS-2.

To generate pBXMCS-2::P_xyl_-*gafYZ*^CB13b1a^, *gafYZ* from *C. crescentus* CB13b1a was PCR amplified with primers oNT005 and oNT008, with CB13b1a gDNA as template. The amplicon was PCR purified and digested with NdeI and SacI and ligated into pBXMCS-2.

To generate pBXMCS-2::P_xyl_-*gafYZ*^FWC26^, *gafYZ* from *C. sp.* FWC26 was PCR amplified with primers oNT011 and oNT012, with FWC26 gDNA as template. The amplicon was PCR purified and digested with NdeI and SacI and ligated into pBXMCS-2.

To generate pBXMCS-2::P_xyl_-*gafYZ*^Cseg^, *gafYZ* from *C. segnis* was PCR amplified with primers oNT017 and oNT018, with *C. segnis* gDNA as template. The amplicon was PCR purified and digested with NdeI and SacI and ligated into pBXMCS-2.

To generate pBXMCS-2::P_xyl_-*gafYZ*^Bsubv^, *gafYZ* from *B. subv.* was PCR amplified with primers oKRG727 and oKRG728, with *B. subv.* gDNA as template. The amplicon was PCR purified and digested with NdeI and SacI and ligated into pBXMCS-2.

To generate pBXMCS-2::P_xyl_-*gafYZ*^CB37^, *gafYZ* from *S. leidyi* CB37 was PCR amplified with primers oDZ007 and oDZ008, with CB37 gDNA as template. The amplicon was PCR purified and digested with NdeI and SacI and ligated into pBXMCS-2.

To generate pBXMCS-2::P_xyl_-*egfp*, *egfp* from pXGFPC-2 was PCR amplified with primers oJT38 and oKG760. The amplicon was PCR purified and digested with NdeI and SacI and ligated into pBXMCS-2.

To generate pBXMCS-6::P_xyl_-*gafYZ*^Cc^, *gafYZ* from *C. crescentus* CB15N was PCR amplified with primers oKRG92 and oKRG401, with CB15N gDNA as template. The amplicon was PCR purified and digested with NdeI and SacI and ligated into pBXMCS-6.

To generate pNPTS138-CCNA_02899::*tetR*, 1 kbp regions up- and downstream of the intergenic space between CCNA_02899 and CCNA_02900 were amplified with the primer pairs oKRG646/oKRG647 and oKRG680/oKRG681, respectively. The tetracycline resistance cassette (*tet^R^*) was amplified with the primer pair oKRG648/oKRG649. All three PCR products were fused via SOE-PCR using the primer pair oKRG646/oKRG681, gel-purified, digested with AflII and NheI and ligated into pNPTS138.

To generate pRVMCS-2::P*_gafYZ_*-*gafYZ*^FWC2^, pRVMCS-2::P*_gafYZ_*-*gafYZ*^CB4^, pRVMCS-2::P*_gafYZ_*-*gafYZ*^FWC38^, pRVMCS-2::P*_gafYZ_*-*gafYZ*^FWC14^, pRVMCS-2::P*_gafYZ_*-*gafYZ^B. subv.^*, and pRVMCS-2::P*_gafYZ_*-*gafYZ*^CB37^, pRVMCS-2 was first linearized with the inverse PCR primers oDZ208/oDZ209. P*_gafYZ_*-*gafYZ* was amplified from FWC2, CB4, FWC38, FWC14, *B. subv.* and CB37 genomic DNA using primer pairs oDZ210/oDZ211, oDZ212/oDZ213, oDZ214/oDZ215, oDZ216/oDZ217, oDZ218/oDZ219, oDZ220/oDZ221, respectively. The resulting fragments were assembled into the linearized pRVMCS-2 using Gibson assembly.

To generate pBVMCS-2::P*_gafYZ_*-*gafYZ*^FWC2^, pBVMCS-2::P*_gafYZ_*-*gafYZ*^CB4^, pBVMCS-2::P*_gafYZ_*-*gafYZ*^FWC38^, pBVMCS-2::P*_gafYZ_*-*gafYZ*^FWC14^, pBVMCS-2::P*_gafYZ_*-*gafYZ^B. subv.^*, and pBVMCS-2::P*_gafYZ_*-*gafYZ*^CB37^, pRVMCS-2 was first linearized with the inverse PCR primers oDZ170/oDZ171. P*_gafYZ_*-*gafYZ* was amplified from FWC2, CB4, FWC38, FWC14, *B. subv.* and CB37 genomic DNA using primer pairs oDZ240/oDZ241, oDZ242/oDZ243, oDZ244/oDZ245, oDZ246/oDZ247, oDZ248/oDZ249, oDZ250/oDZ251, respectively. The resulting fragments were assembled into the linearized pRVMCS-2 using Gibson assembly.

## Strains

Insertions and deletions were PCR-verified using primers flanking the genetic alteration. Homologous recombination was performed with 2-step recombination as previously described^51^. Plasmids were isolated using Zymo Plasmid Miniprep kit. Electroporation was used to introduce replicating and recombination plasmids across all α-proteobacterial species.

To generate KG755, KG758, KG760, KG762, KG764, KG766, KG768, KG770, KG774, KG778 and KG780 the P*_xyl_*-empty vector (pBXMCS-2, *kan^R^*) was electroporated into CB15 (ML83), CB15J (ML126), CB15F (ML124), CB2 (ML125), CB13b1a (ML128), bNY30a (ML127), FWC26 (ML133), *C. segnis* (ML2688), CB1 (KG772), CB37 (ML139), and *B. subv.* (ML2689), respectively.

To generate KG756, KG759, KG761, KG775 and KG789, pBXMCS-2-P_xyl_-*gafYZ*^Cc^ was electroporated into CB15 (ML83), CB15J (ML126), CB15F (ML124), CB1 (KG772) and ML2906, respectively. To generate KG763, pBXMCS-2-P*_xyl_*-*gafYZ*^CB2^ was electroporated into CB2 (ML125). To generate KG765, pBXMCS-2-P*_xyl_*-*gafYZ*^CB13b1a^ was electroporated into CB13b1a (ML128). To generate KG767, pBXMCS-2-P*_xyl_*-*gafYZ*^bNY30a^ was electroporated into bNY30a (ML127). To generate KG769, pBXMCS-2-P*_xyl_*-*gafYZ*^FWC26^ was electroporated into FWC26 (ML133). To generate KG771, pBXMCS-2-P*_xyl_*-*gafYZ^Cseg^* was electroporated into *C. segnis* (ML2688). To generate KG776, pBXMCS-2-P*_xyl_*-*gafYZ^B. subv.^* was electroporated into CB15N (ML76). To generate KG777, pBXMCS-2-P*_xyl_*-*gafYZ*^CB37^ was electroporated into CB15N (ML76). To generate KG779, pBXMCS-2-P*_xyl_*-*egfp* was electroporated into CB37 (ML139). To generate KG781 and KG790, pBXMCS-2-P*_xyl_*-*egfp* was electroporated into *B. subv.* (ML2689) and CB15N (ML76), respectively. To generate KG791-KG794, the plasmids pRVMCS-2, pRVMCS-2::P*_gafYZ_*-*gafYZ*^FWC2^, pBVMCS-2 and pRVMCS-2::P*_gafYZ_*-*gafYZ*^FWC2^ were electroporated into FWC2 (ML134), respectively. To generate KG795-KG798, the plasmids pRVMCS-2, pRVMCS-2::P*_gafYZ_*-*gafYZ*^CB4^, pBVMCS-2 and pRVMCS-2::P*_gafYZ_*-*gafYZ*^CB4^ were electroporated into CB4 (ML137), respectively. To generate KG799-KG802, the plasmids pRVMCS-2, pRVMCS-2::P*_gafYZ_*-*gafYZ*^FWC38^, pBVMCS-2 and pRVMCS-2::P*_gafYZ_*-*gafYZ*^FWC38^ were electroporated into FWC38 (ML131), respectively. To generate KG803-KG806, the plasmids pRVMCS-2, pRVMCS-2::P*_gafYZ_*-*gafYZ*^FWC14^, pBVMCS-2 and pRVMCS-2::P*_gafYZ_*-*gafYZ*^FWC14^ were electroporated into FWC14 (ML132), respectively. To generate KG807-KG810, the plasmids pRVMCS-2, pRVMCS-2::P*_gafYZ_*-*gafYZ^B. subv.^*, pBVMCS-2 and pRVMCS-2::P*_gafYZ_*-*gafYZ^B. subv.^* were electroporated into *B. subv.* (ML2689), respectively. To generate KG811-KG814, the plasmids pRVMCS-2, pRVMCS-2::P*_gafYZ_*-*gafYZ*^CB37^, pBVMCS-2 and pRVMCS-2::P*_gafYZ_*-*gafYZ*^CB37^ were electroporated into CB37 (ML139), respectively.

To generate KG757, the plasmid pNPTS138-CCNA_02899::*tetR* was introduced into CB15 (ML83) via 2-step recombination. pBXMCS-2-P_xyl_-*gafYZ*^Cc^ was then electroporated into the resulting strain.

## Growth conditions

All *Caulobacter* strains were grown at 30°C in the rich medium PYE (0.2% w/v bactopeptone, 0.1% w/v g/L yeast extract, 0.03% w/v MgSO4 and 0.5 mM CaCl_2_) shaking in flasks or on plates with 1.5% agar. Antibiotics were used at the following concentrations (liquids: plates) – chloramphenicol 2 μg/mL: 1 μg/mL; kanamycin 5 μg/mL: 25 μg/mL; oxytetracyline 1 μg/mL: 2 μg/mL. To induce or repress expression from the xylose promoter, strains were grown in PYE supplemented with 0.3% (w/v) xylose or 0.2% (w/v) glucose, respectively. All strains bearing a plasmid with xylose-inducible promoter were grown in glucose repression overnight until xylose induction (or continued glucose repression) upon entering stationary phase. Transformations of strains were done as previously described^52^. *E. coli* strains were grown in LB (10 g/L NaCl, 10 g/L tryptone, 5 g/L yeast extract) and supplemented with antibiotics at the following concentrations (liquids: plates) – chloramphenicol 20 μg/mL: 30 μg/mL; kanamycin 30 μg/mL: 50 μg/mL; oxytetracyline 12 μg/mL: 12 μg/mL.

## Bioinformatic analyses of sequence alignments across α-*proteobacteria*

GTA detection across all complete α-*proteobacterial* reference genomes at NCBI RefSeq (956 genomes, as of 2025) as well as 11 additional genomes from our panel was performed using GTA-Hunter^17^. Detection of at least 6 GTA genes in a localized area in a genome counted as a positive GTA cluster. GafY homologs were detected across genomes with 5 iterative PSI-BLAST^53^ searches. RogA and GafZ homologs were detected across genomes with BlastP^54^ with a 1E-5 cutoff using a Reciprocal Best Hit method^55^.

Categorization of GafZ homologs as either proper GafY/GafZ, orphan GafZ or GafA homologs was performed as follows: GafY and GafZ homologs were detected with iterative PSI-Blast or BlastP, respectively, across the α-proteobacterial genomes. Given that GafA is a fusion of GafY and GafZ, the GafY and GafZ query sequences should target the same protein in a genome if the protein is GafA, while they will target separate but nearby subject proteins if the species contains bicistronic GafY and GafZ. Using this logic, subject protein sequences were categorized as GafA if both GafY and GafZ consensus searches targeted the same protein. If GafY and GafZ aligned to target proteins nearby one another, then the GafZ subject was categorized as GafZ. Otherwise, a GafZ subject with no nearby GafY was categorized as an orphan GafZ homolog.

## Species tree generation

A species tree of the species panel was generated based on an alignment of 27 concatenated ribosomal protein genes (*rpsD, rplD, rpsC, rplF, rpsK, rplA, rplI, rpsG, rplP, rplX, rpsH, rplJ, rplK, rplT, rplM, rpsI, rplB, rplV, rpsE, rplO, rpsA, rpsB, rpmE2, rpsF, rpsT, rplU, rplQ*) as done previously^56^. Geneious Alignment software (Geneious, version 2023.2.1) was used to align concatenated nucleotide sequences and the tree was built using the built-in RAxML (version 8.2.11), with the GTR GAMMA nucleotide model and a rapid hill-climbing algorithm.

## GTA cluster alignment

The major capsid protein, encoded by CCNA_02872, was searched across each species. The surrounding flanking region was extracted, guided by the commonality of the cluster often starting with a terminase-like protein (homologous to CCNA_02880) through to a dnaJ-class protein (homologous to CCNA_02860), with the bounds of the GTA cluster being less clear as species distance widened. The homologs of the tail fiber (CCNA_02456), *rogA* (CCNA_00080), the *Rhodobacter capsulatus* repressor *rcc00280*, and *gafYZ* (CCNA_01111/CCNA_01112) were also extracted for each species. All loci were aligned and visualized with Clinker (https://github.com/gamcil/clinker)^57^.

## Total DNA Isolation

Total DNA was extracted on samples after induction or repression in stationary phase. To extract total DNA, 1 mL of corresponding cultures was pelleted by centrifugation for 1 min at 14,000 rpm. Pellets were resuspended in 600 μL Cell Lysis Solution (Qiagen) and incubated at 80°C for 5 min. A total of 50 μg of RNAse A was then added to the cell lysate and incubated at 37°C for 30 min to digest cellular RNAs. Proteins were precipitated from the lysate by adding 200 μL of Protein Precipitation Solution (Qiagen), vortexing and setting the sample on ice for 30 min, and subsequent pelleting for 10 min at 14,000 rpm. The supernatant was then mixed with 600 μL of isopropanol and inverted 10 times to precipitate the DNA. The DNA was pelleted via centrifugation at 14,000 rpm for 3 min, washed once with 70% ethanol, and resuspended in 200 μL of H_2_O. After purification, total DNA was separated via gel electrophoresis for 55 min at 100 V on a 1% agarose gel with ethidium bromide. All wells were loaded with 2 µg DNA. 1kb Plus DNA ladder (NEB) is loaded in the first well of each gel.

## GTA and genomic DNA sequencing and alignments

Short-read Illumina sequencing was performed at SeqCenter using standard methods. Briefly, libraries were assembled from isolated DNA samples using tagmentation-based Illumina DNA library kits and sequencing was performed on an Illumina NovaSeq X Plus sequencer. Samples for GTA and gDNA were gel-extracted from well-separated 1% agarose gels using the Zymo Gel Extraction kit.

Total gDNA from each GTA-producing species were sequenced and compared to reported genomes. Published genomes were used for CB15N (NC_011916.1), CB15 (NC_002696.2), CB1 (NZ_CP023314), CB13b1a (NZ_CP023315.3), CB2 (NZ_CP034122.1), FWC26 (NZ_CP033875, NZ_CP033873, NZ_CP033874) and *C. segnis* (NC_014100.1). Discrepancies between reported contigs/genome and short-read sequences were resolved using a combination of *de novo* assembly of sequencing reads followed by a Mauve alignment^58^ (Geneious, default settings) of output contigs to the reported genome, as described below. For CB2, short sequencing reads were aligned to the reported CB2 genome (genbank CP034122.1) with the Geneious mapper with up to 100 iterations of fine tuning. The resulting consensus sequence was then aligned with Mauve (in Geneious, default settings) to the 34 de novo assembled contigs (SeqCenter). The resulting ordered contigs were concatenated and circularized to generate the full circular genome. For CB15J, long-read sequencing was performed by Plasmidsaurus. The generated contigs were then assembled using Mauve, using CB15N’s genome as template. The resulting contigs were concatenated and short reads were aligned using the Geneious mapper, with finetuning. For CB15F, long-read sequencing was performed by Plasmidsaurus, which yielded one contiguous circular contig for each genome which was used for further analysis. Origins were set using OriFinder^59^.

Paired-end sequencing reads of GTA and gDNA were aligned to their respective genomes using Bowtie 2^60^. Mapped reads were then sorted and indexed using samtools. Initial visualization was performed with IGV. Binning across windows (5 kbp for all chromosomes, 500 and 100 bp windows for FWC26 Plasmid 1 and Plasmid 2, respectively) was performed with IGVtools^61^, with the mean coverage computed across each bin for all samples. Subsequent .wig files were visualized using simple plotting tools in Rstudio (version 2023.3.0.386). Raw and processed files are available at NCBI GEO, accession number GSE338823.

## GTA induction and transfer

Constitutive overexpression of *gafYZ* was achieved by spotting ten-fold serial dilutions of strains grown overnight into stationary phase in test tubes onto PYE agar supplemented with appropriate antibiotic and inducer (0.3% xylose) or repressor (0.2% glucose), respectively. Plates were imaged after 2 days of growth at 30°C.

For liquid induction, colonies were inoculated into flasks and grown overnight in PYE with appropriate antibiotic and repressor. Once reaching stationary phase (approximately 1.2-1.5 OD_600_), 1-2 mL of culture was harvested for gDNA, if applicable, and inducer was added to the appropriate concentration and incubated at 30°C for 3 hours, at which point culture was harvested for total DNA isolation.

For liquid induction for transfer assays, the donor strain (CB15, *tet^R^* at CCNA_02899, pBXMCS-6::P*_xyl_*-*gafYZ*^Cc^) and the empty vector (pBXMCS-2, *kan^R^*) bearing strains were grown up separately in 250 mL flasks containing PYE supplemented with 0.2% glucose. Once cultures reached an OD_600_ of ∼1.2-1.4, cultures were split into 125 mL flasks containing either 12 mL of donor, 12 mL of recipient, or 6 mL of donor mixed with 6 mL of recipient. Cultures were then induced by addition of 0.3% xylose and incubated overnight shaking at 30°C. One milliliter of each culture was then spun down and plated on plates containing PYE + 1.5% agar, supplemented with 0.3% xylose, tetracycline and kanamycin. Resulting double resistant colonies were enumerated and validated by test streaking on plates bearing appropriate antibiotics.

## Timelapse microscopy

Corresponding empty vector cultures were grown into early stationary phase (OD_600_ = 1.0), spun down at 8000 g for 10 minutes, and filtered through a 0.2 µm filter. Filtrate was used to prepare 1% spent medium agar pads supplemented with antibiotic and a 1:100,000 dilution of SYBR Gold (Invitrogen) from stock. Strains bearing either the P*_xyl_*-*gafYZ* plasmid or empty vector were grown overnight to stationary phase (OD_600_ = 1.3) with 0.2% glucose, at which point 0.8 µL of either culture was spotted onto the agarose pads. Cells were imaged with phase contrast and epifluorescence on a Zeiss Axio Observer 7 microscope using a 100×/1.4 oil immersion objective, a Colibri 7 LED illumination system, and a Prime 95B BI CMOS camera with Zen Microscopy software. Twelve representative fields of view per condition were imaged every 5 minutes for 24 hours at 30°C. Timelapse series were processed with Fiji/ImageJ using the Image Stabilizer plugin^62^. Timestamps of each series were defined at the earliest point at which a clear image could be resolved–within 40 minutes for CB15N and 90 minutes for CB2 and FWC26. Equivalent brightness thresholds were applied to phase contrast and fluorescent channel images of the same species.

