## Supplementary material for "Gene transfer agent production is a conserved feature across the *Caulobacterales*": Document S1

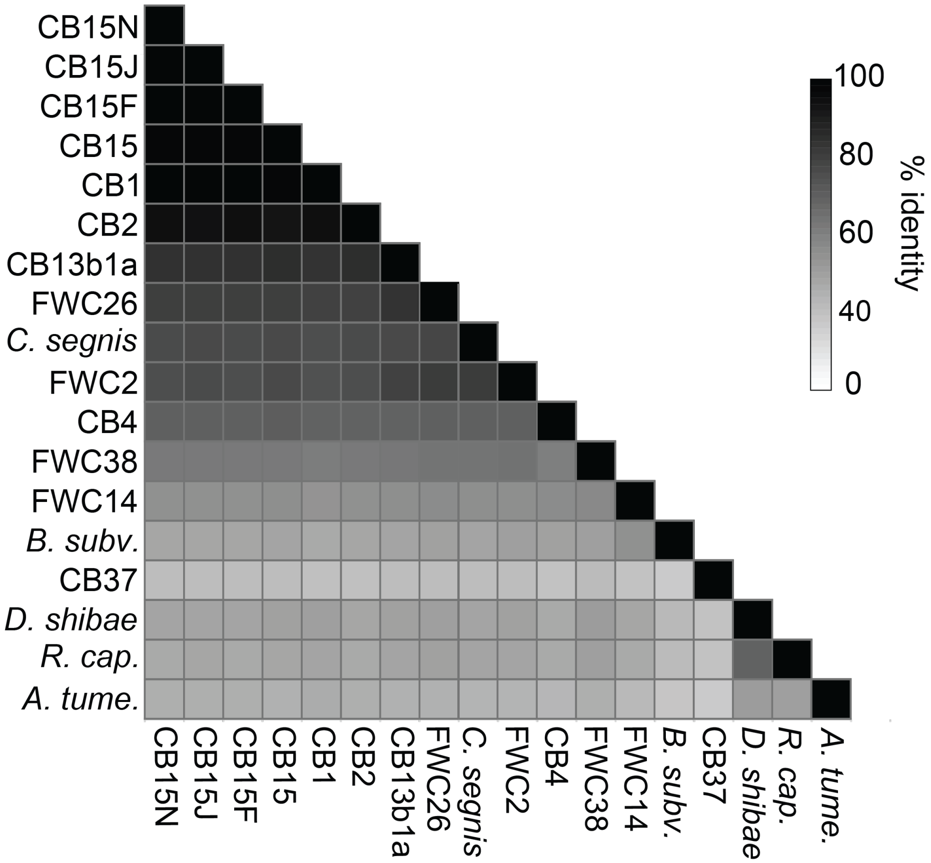


**Figure S1. Conservation of GTA cluster genes across the α-*proteobacterial* species panel**

Pairwise percent identity matrix between the putative GTA main cluster between strains. Color scale is indicated.

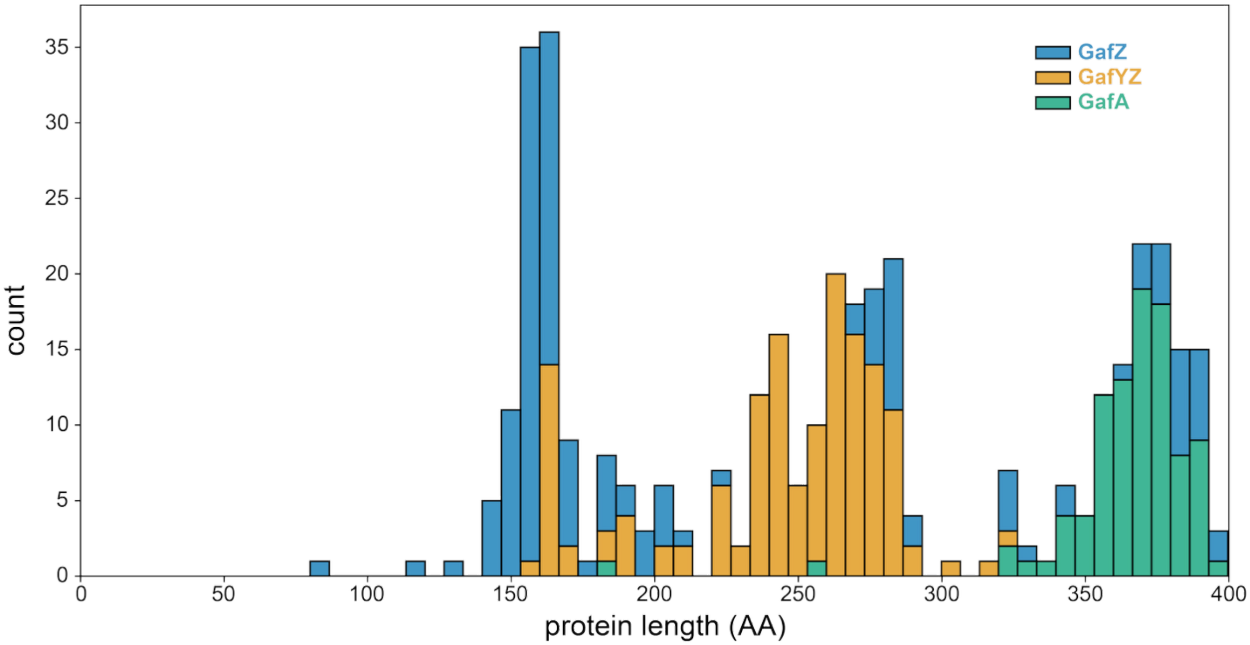


**Figure S2. Distribution of lengths of GafZ/GafA across α-*proteobacteria*.**

Histogram of lengths of GafZ across different genome configurations in all complete annotated α-*proteobacterial* genomes: GafZ alone (blue, n = 151), GafZ with a preceding GafY (yellow, n = 151) and GafY fused to GafZ, referred to as GafA (green, n = 94).

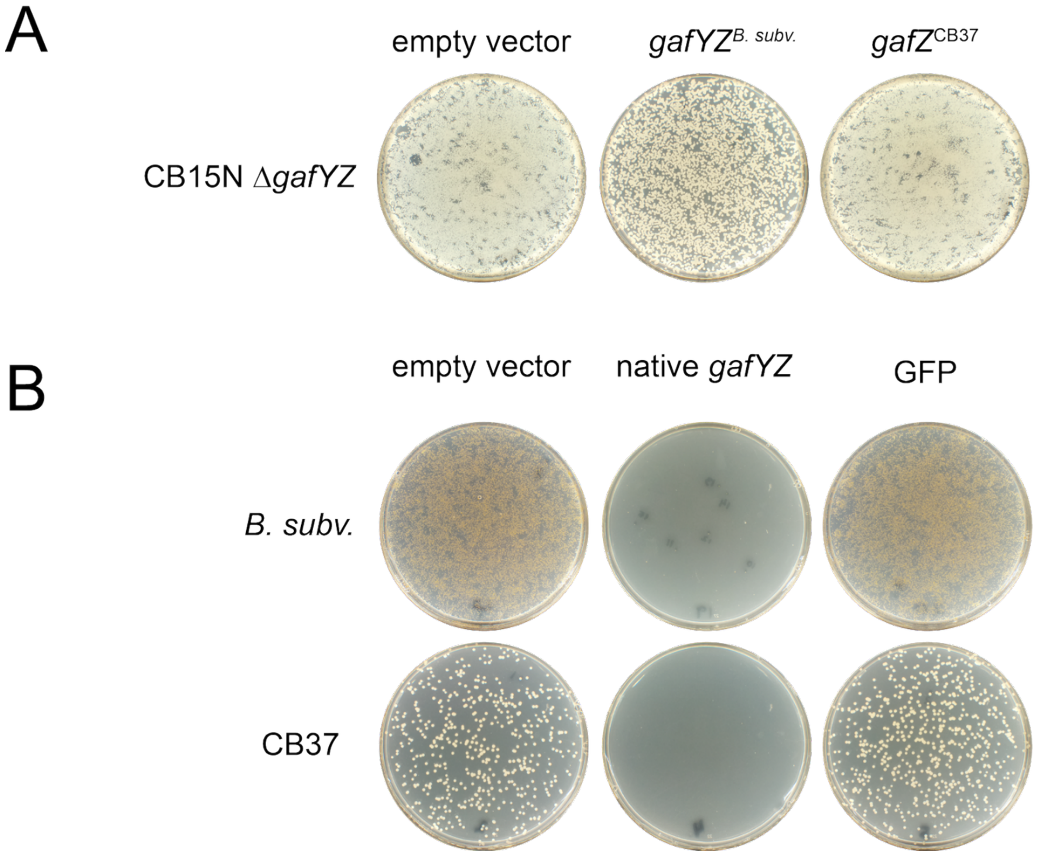


**Figure S3. Incompatibility of *gafYZ* overexpression vectors with various strains.**

(A) Transformation plates of empty vector, $P_{xyl}$-$gafYZ^{B.\ subv.}$ and $P_{xyl}$-$gafYZ^{\mathrm{CB37}}$ into a CB15N Δ*gafYZ* strain.

(B) Transformation plates of empty vector, $P_{xyl}$-$gafYZ^{B.\ subv.}$ or $P_{xyl}$-$gafYZ^{\mathrm{CB37}}$, and $P_{xyl}$-*gfp* into *Brevundimonas subvibrioides* and *Sphinomonas leidyi* CB37, respectively.

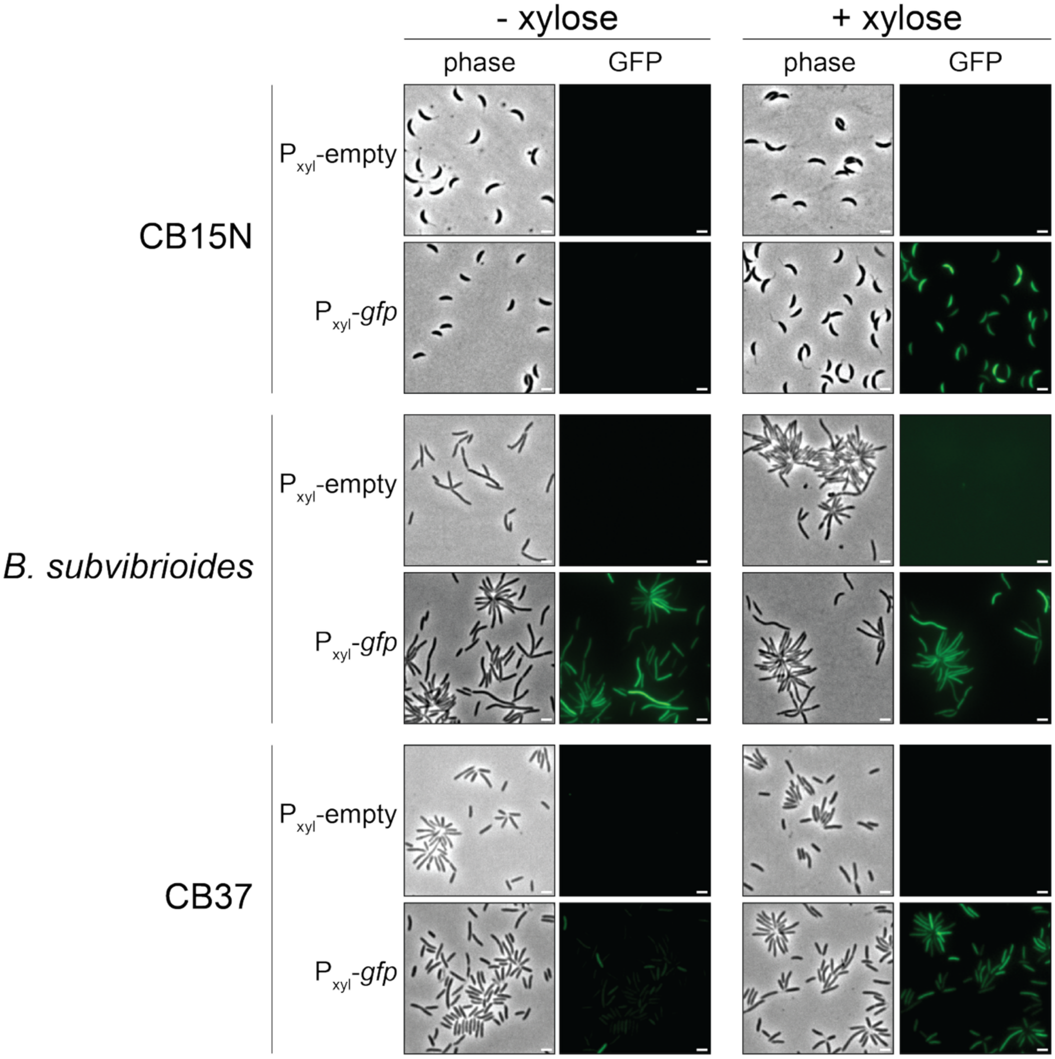



**Figure S4. Leaky expression from *xyl* promoters across various strains.**

Expression of *eGFP* under the control of a *xyl* promoter on a high-copy vector (pBXMCS) in *B. subv.* and CB37. Other strains not shown.

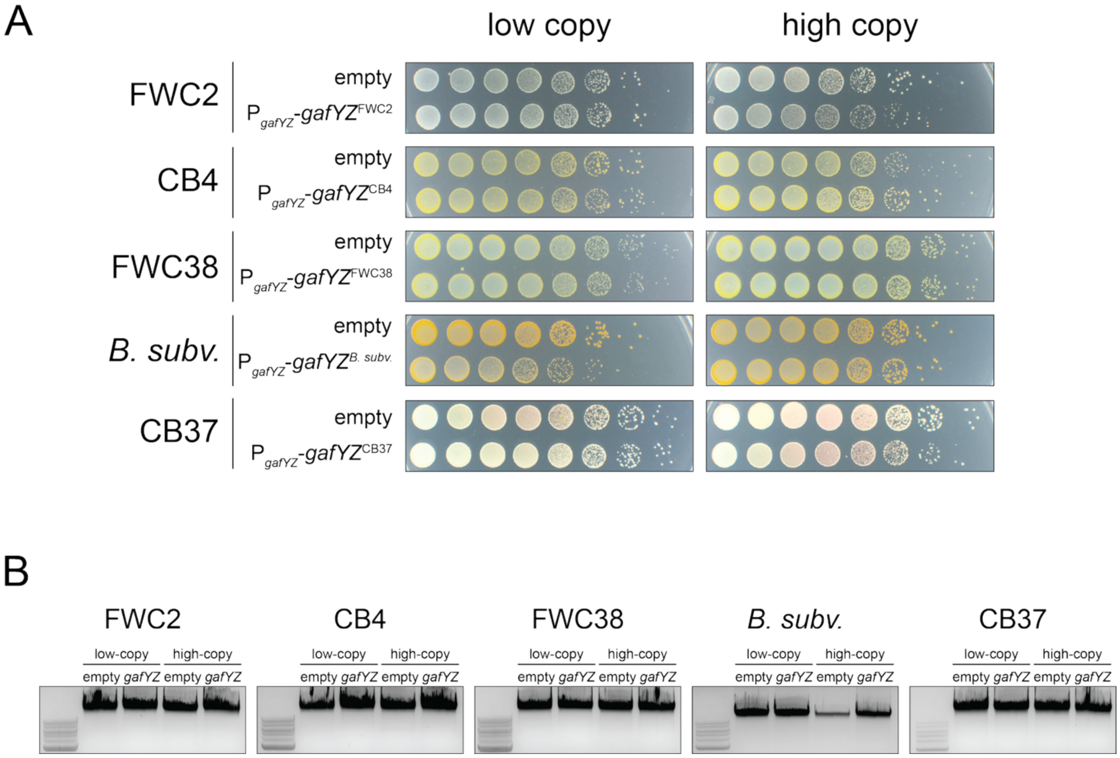


**Figure S5. Absence of GTA-mediated loss of viability and GTA production in native *gafYZ* on low and high copy vectors across species**

(A) Colony forming units (10-fold dilutions) of stationary phase cultures of various strains bearing either empty vector or the native *gafYZ* driven by its native promoter on low and high-copy vectors.

(B) Gel electrophoresis of total DNA isolation from species bearing either empty vector of the native *gafYZ* driven by its native promoter on low and high-copy vectors.

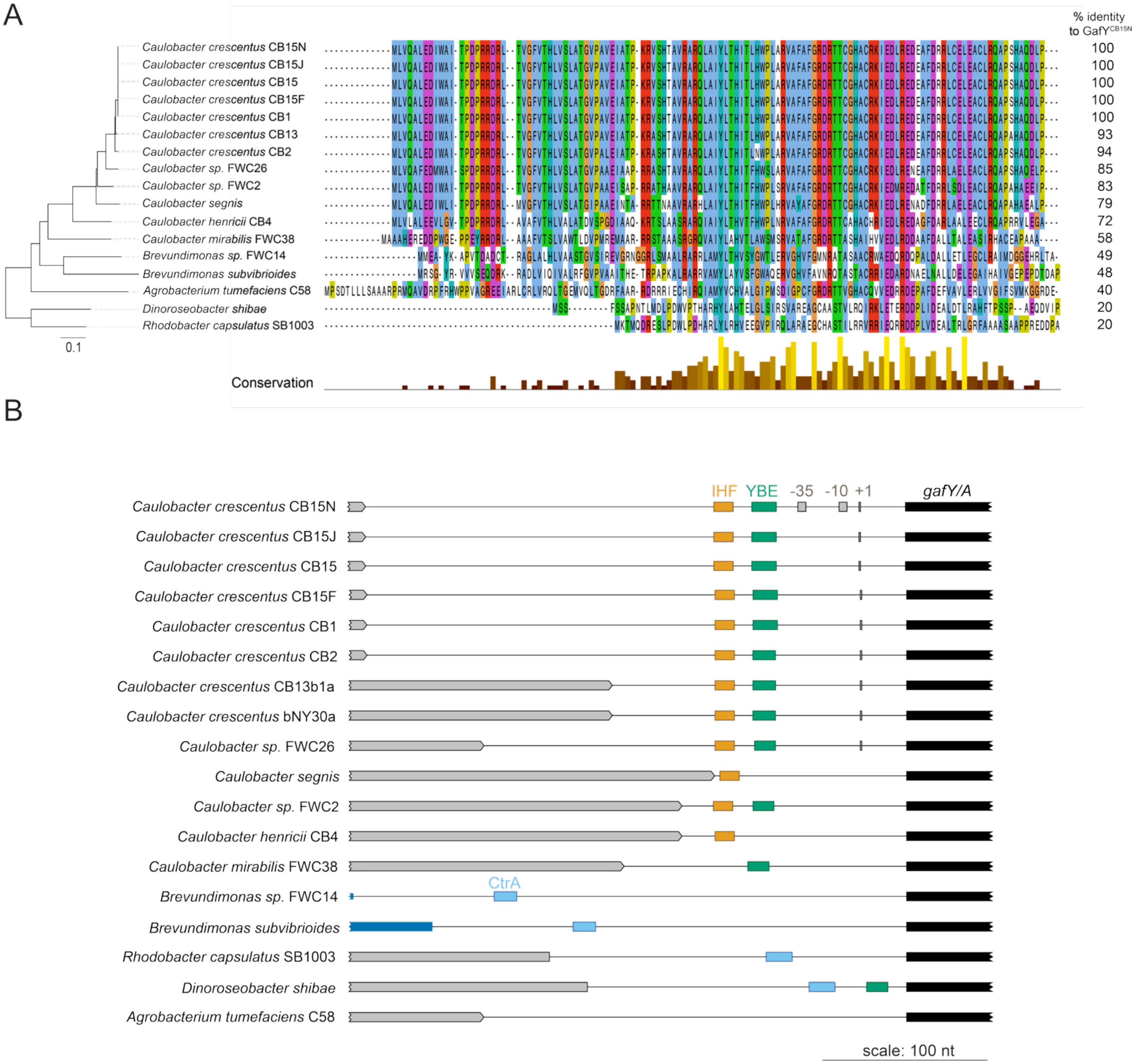


**Figure S6. Variability of the GafY protein sequence and promoter motifs**

(A) Alignment of the GafY protein (the GafY-like region of GafA in *Dinoroseobacter* and *Rhodobacter*) alongside the maximum likelihood protein tree. Percent identity to the CB15N GafY amino acid sequence is shown on the right.

(B) Alignment of the *gafYZ* promoter region, showing neighboring loci, with annotations showing predicted IHF, GafY-binding element (YBE), CtrA, -35, -10, and +1 transcription start sites.

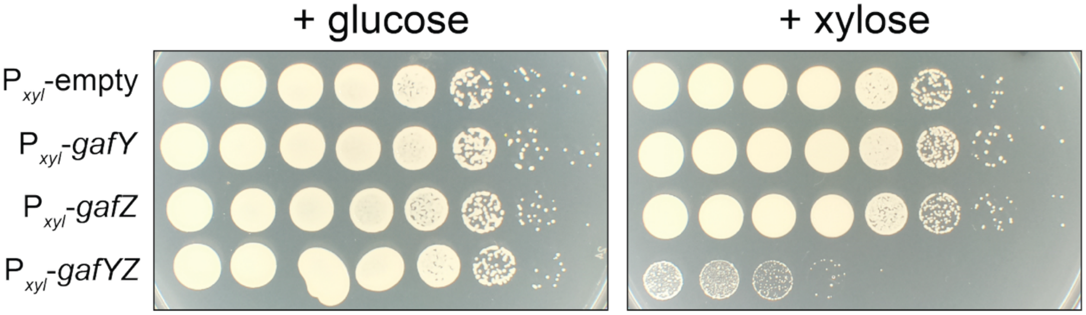


**Figure S7. Lethality of *gafYZ* overexpression in CB15N**

Colony forming units (10-fold serial dilution) of CB15N bearing various high copy xylose inducible constructs on glucose (repressing) and xylose (inducing) plates.

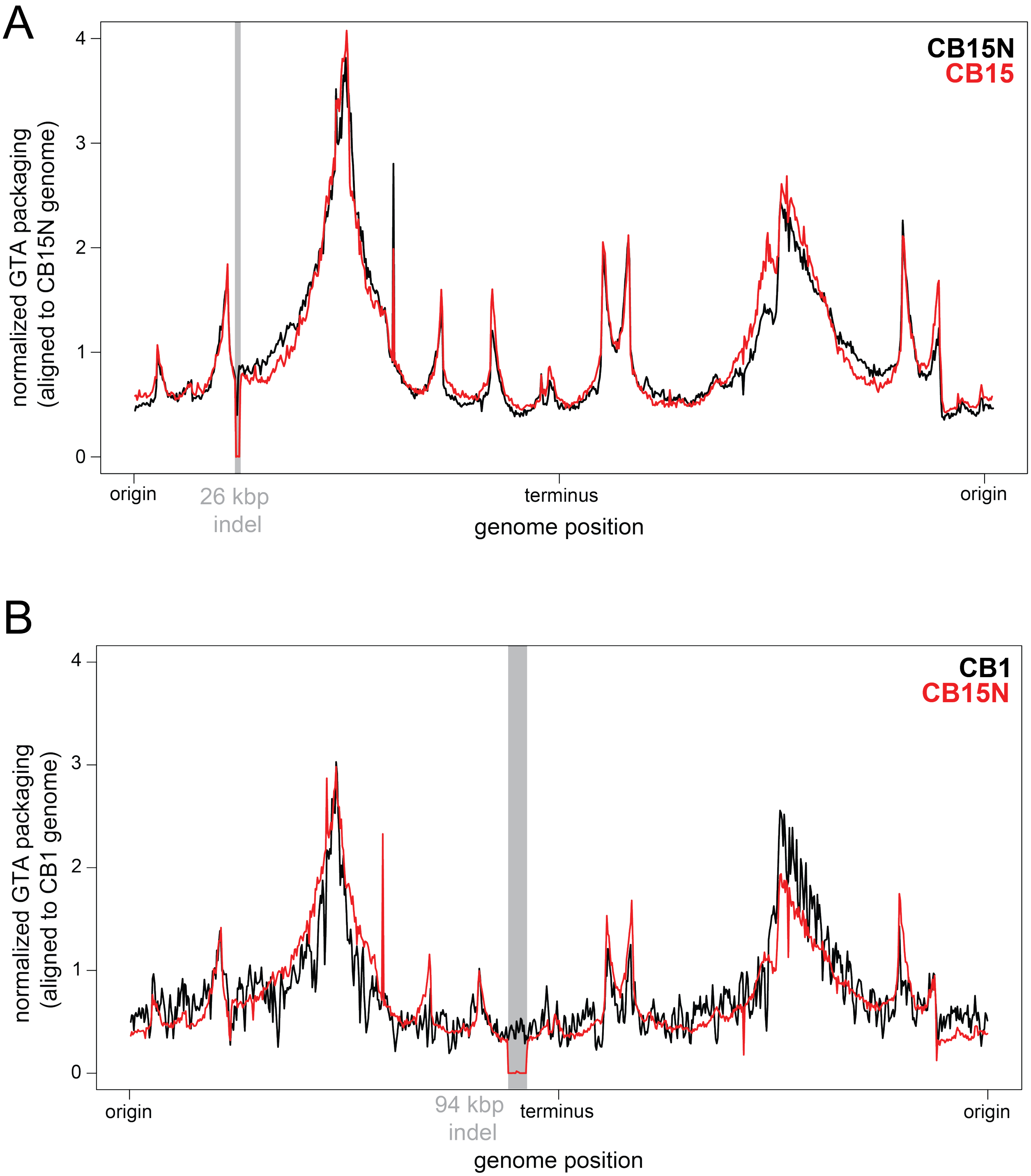


**Figure S8. Cross-species comparison of packaging highlighting large indels.**

(A)
(B)

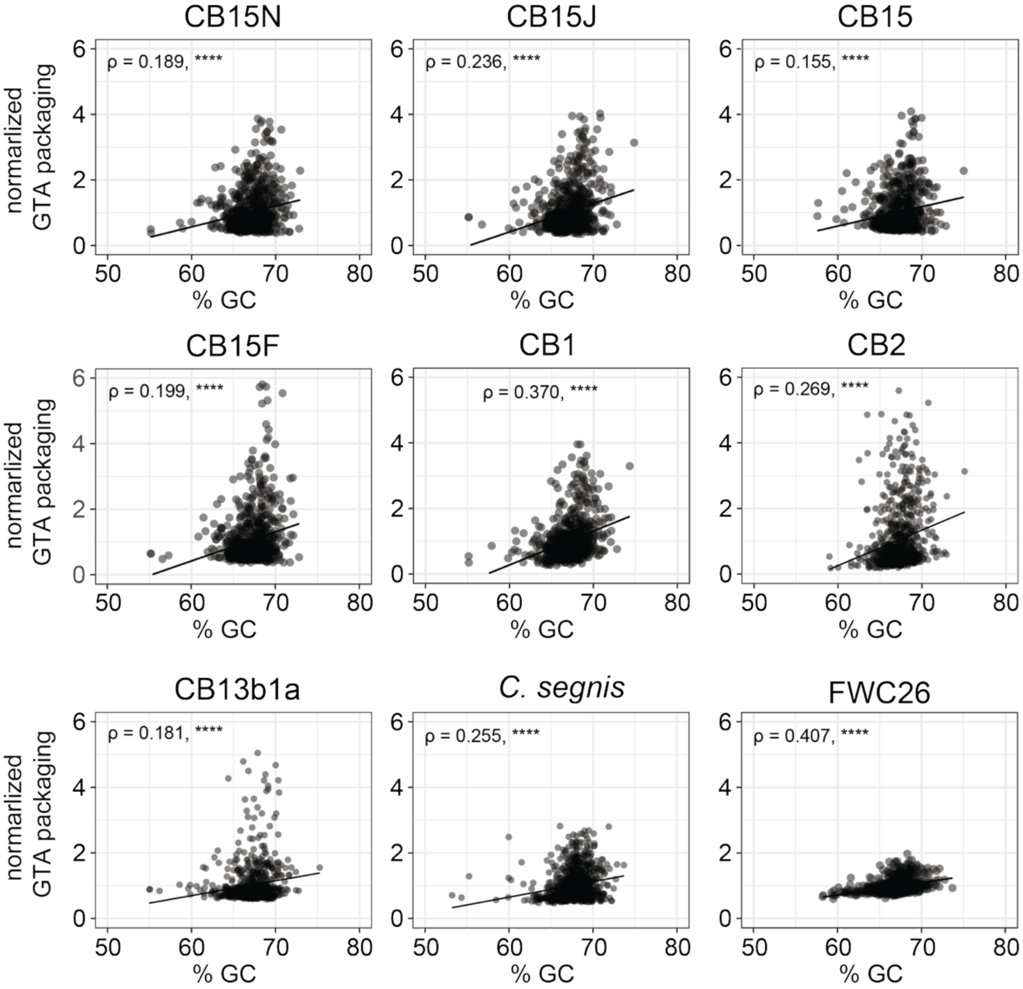


**Figure S9. Incompatibility of *gafYZ* overexpression vectors with various strains.**

GTA packaging, normalized to gDNA depth, of each 5 kbp window as a function of % GC content of the window for each species. Line of best fit is indicated. **** p-value $< 0.0001$ by Spearman correlation test.

### Table S1. Strains used in this study

| BACTERIAL STRAINS | SOURCE | IDENTIFIER |
| --- | --- | --- |
| *Caulobacter crescentus* CB15N | Michael Laub | ML76 |
| *Caulobacter crescentus* CB15N, pBXMCS-2 | Gozzi et al.[23] | ML3670 |
| *Caulobacter crescentus* CB15N, pBXMCS-2::$P_{xyl}$-$gafYZ^{\text{Cc}}$ | Gozzi et al.[23] | ML3673 |
| *Caulobacter crescentus* CB15 | Michael Laub | ML83 |
| *Caulobacter crescentus* CB15, pBXMCS-2 | This paper | KG755 |
| *Caulobacter crescentus* CB15, pBXMCS-2::$P_{xyl}$-$gafYZ^{\text{Cc}}$ | This paper | KG756 |
| *Caulobacter crescentus* CB15, $tet^R$ at CCNA_02899, pBXMCS-6::$P_{xyl}$-$gafYZ^{\text{Cc}}$ | This paper | KG757 |
| *Caulobacter crescentus* CB15J | Michael Laub | ML126 |
| *Caulobacter crescentus* CB15J, pBXMCS-2 | This paper | KG758 |
| *Caulobacter crescentus* CB15J, pBXMCS-2::$P_{xyl}$-$gafYZ^{\text{Cc}}$ | This paper | KG759 |
| *Caulobacter crescentus* CB15F | Michael Laub | ML124 |
| *Caulobacter crescentus* CB15F, pBXMCS-2 | This paper | KG760 |
| *Caulobacter crescentus* CB15F, pBXMCS-2::$P_{xyl}$-$gafYZ^{\text{Cc}}$ | This paper | KG761 |
| *Caulobacter crescentus* CB1 | Michael Laub | KG772 |
| *Caulobacter crescentus* CB1, pBXMCS-2 | This paper | KG774 |
| *Caulobacter crescentus* CB1, pBXMCS-2::$P_{xyl}$-$gafYZ^{\text{Cc}}$ | This paper | KG775 |
| *Caulobacter crescentus* CB2 | Michael Laub | ML125 |
| *Caulobacter crescentus* CB2, pBXMCS-2 | This paper | KG762 |
| *Caulobacter crescentus* CB2, pBXMCS-2::$P_{xyl}$-$gafYZ^{\text{CB2}}$ | This paper | KG763 |
| *Caulobacter crescentus* CB13b1a | Michael Laub | ML128 |
| *Caulobacter crescentus* CB13b1a, pBXMCS-2 | This paper | KG764 |
| *Caulobacter crescentus* CB13b1a, pBXMCS-2::$P_{xyl}$-$gafYZ^{\text{CB13b1a}}$ | This paper | KG765 |
| *Caulobacter sp.* FWC26 | Michael Laub | ML133 |
| *Caulobacter sp.* FWC26, pBXMCS-2 | This paper | KG768 |
| *Caulobacter sp.* FWC26, pBXMCS-2::$P_{xyl}$-$gafYZ^{\text{FWC26}}$ | This paper | KG769 |
| *Caulobacter segnis* ATCC 21756 | Michael Laub | ML2688 |
| *Caulobacter segnis* ATCC 21756, pBXMCS-2 | This paper | KG770 |
| *Caulobacter segnis* ATCC 21756, pBXMCS-2::$P_{xyl}$-$gafYZ^{\text{Cseg}}$ | This paper | KG771 |
| *Caulobacter sp.* FWC2 | Michael Laub | ML134 |
| *Caulobacter henricii* CB4 | Michael Laub | ML137 |
| *Caulobacter fusiformis* CB27 | Michael Laub | ML136 |
| *Caulobacter mirabilis* FWC38 | Michael Laub | ML131 |
| *Brevundimonas sp.* FWC14 | Michael Laub | ML132 |
| *Brevundimonas subvibrioides* ATCC 15264 | Michael Laub | ML2689 |
| *Sphingomonas leidyi* CB37 | Michael Laub | ML139 |
| *Agrobacterium tumefaciens* C58 | Clay Fuqua | C58 |
| *Caulobacter crescentus* CB15N $\Delta gafYZ$ | This paper | KG541 |
| *Caulobacter crescentus* CB15N $\Delta gafYZ$, pBXMCS-2 | This paper | KG775 |
| *Caulobacter crescentus* CB15N $\Delta gafYZ$, pBXMCS-2::$P_{xyl}$-$gafYZ^{B.\ subv.}$ | This paper | KG776 |
| *Caulobacter crescentus* CB15N $\Delta gafYZ$, pBXMCS-2::$P_{xyl}$-$gafYZ^{\text{CB37}}$ | This paper | KG777 |
| *Sphingomonas leidyi* CB37, pBXMCS-2 | This paper | KG784 |
| *Sphingomonas leidyi* CB37, pBXMCS-2::$P_{xyl}$-*egfp* | This paper | KG785 |
| *Brevundimonas subvibrioides* ATCC 15264, pBXMCS-2 | This paper | KG786 |

| | | |
|---|---|---|
| *Brevundimonas subvibrioides* ATCC 15264, pBXMCS-2::$P_{xyl}$-*egfp* | This paper | KG787 |
| *Caulobacter crescentus* CB15N Flip 1-5 (inversion between nt 3,611,123 and nt 4,038,432) | Tran N et al.[37] | ML2906 |
| *Caulobacter crescentus* CB15N Flip 1-5, pBXMCS-2::$P_{xyl}$-$gafYZ^{Cc}$ | This paper | KG789 |
| *Caulobacter crescentus* CB15N, pBXMCS-2::$P_{xyl}$-*egfp* | This paper | KG790 |
| *Caulobacter crescentus* CB15N, pBXMCS-2::$P_{xyl}$-$gafY^{Cc}$ | Gozzi et al.[23] | KG319 |
| *Caulobacter crescentus* CB15N, pBXMCS-2::$P_{xyl}$-$gafZ^{Cc}$ | Gozzi et al.[23] | KG317 |
| *Caulobacter sp.* FWC2, pRVMCS-2 | This paper | KG791 |
| *Caulobacter sp.* FWC2, pRVMCS-2::P*gafYZ*-$gafYZ^{FWC2}$ | This paper | KG792 |
| *Caulobacter sp.* FWC2, pBVMCS-2 | This paper | KG793 |
| *Caulobacter sp.* FWC2, pBVMCS-2::P*gafYZ*-$gafYZ^{FWC2}$ | This paper | KG794 |
| *Caulobacter henricii* CB4, pRVMCS-2 | This paper | KG795 |
| *Caulobacter henricii* CB4, pRVMCS-2::P*gafYZ*-$gafYZ^{CB4}$ | This paper | KG796 |
| *Caulobacter henricii* CB4, pBVMCS-2 | This paper | KG797 |
| *Caulobacter henricii* CB4, pBVMCS-2::P*gafYZ*-$gafYZ^{CB4}$ | This paper | KG798 |
| *Caulobacter mirabilis* FWC38, pRVMCS-2 | This paper | KG799 |
| *Caulobacter mirabilis* FWC38, pRVMCS-2::P*gafYZ*-$gafYZ^{FWC38}$ | This paper | KG800 |
| *Caulobacter mirabilis* FWC38, pBVMCS-2 | This paper | KG801 |
| *Caulobacter mirabilis* FWC38, pBVMCS-2::P*gafYZ*-$gafYZ^{FWC38}$ | This paper | KG802 |
| *Brevundimonas sp.* FWC14, pRVMCS-2 | This paper | KG803 |
| *Brevundimonas sp.* FWC14, pRVMCS-2::P*gafYZ*-$gafYZ^{FWC14}$ | This paper | KG804 |
| *Brevundimonas sp.* FWC14, pBVMCS-2 | This paper | KG805 |
| *Brevundimonas sp.* FWC14, pBVMCS-2::P*gafYZ*-$gafYZ^{FWC14}$ | This paper | KG806 |
| *Brevundimonas subvibrioides* ATCC 15264, pRVMCS-2 | This paper | KG807 |
| *Brevundimonas subvibrioides* ATCC 15264, pRVMCS-2::P*gafYZ*-$gafYZ^{B.subv.}$ | This paper | KG808 |
| *Brevundimonas subvibrioides* ATCC 15264, pBVMCS-2 | This paper | KG809 |
| *Brevundimonas subvibrioides* ATCC 15264, pBVMCS-2::P*gafYZ*-$gafYZ^{B.subv.}$ | This paper | KG810 |
| *Sphingomonas leidyi* CB37, pRVMCS-2 | This paper | KG811 |
| *Sphingomonas leidyi* CB37, pRVMCS-2::P*gafYZ*-$gafYZ^{CB37}$ | This paper | KG812 |
| *Sphingomonas leidyi* CB37, pBVMCS-2 | This paper | KG813 |
| *Sphingomonas leidyi* CB37, pBVMCS-2::P*gafYZ*-$gafYZ^{CB37}$ | This paper | KG814 |

### Table S2. Resources used in this study

| RESOURCE | SOURCE | IDENTIFIER |
| --- | --- | --- |
| **Chemicals, peptides, and recombinant proteins** | | |
| Puregene Cell Lysis Solution | Qiagen | 158116 |
| Chloramphenicol | VWR | 97061-244 |
| D-Glucose | Life Technologies Corporation | A16828.36 |
| Kanamycin sulfate | VWR | 97061-602 |
| PuregeneProtein Precipitation Solution | Qiagen | 158126 |
| SYBR Gold | Life Technologies Corporation | S11494 |
| Oxytetracycline | Sigma | O5875-10G |
| D-Xylose | Life Technologies Corporation | A10643.36 |
| **Commercial Kits** | | |
| Zymo Clean and Concentrator | Zymo Research | D4003 |
| Zymo Gel Extraction kit | Zymo Research | D4001 |
| Zymo Plasmid Miniprep Kit | Zymo Research | D4015 |
| **Deposited data** | | |
| Genomic and GTA DNA sequencing data will be submitted to GEO when repository is available | | |
| **Oligonucleotides** | | |
| See Oligonucleotides in Table S1 | | |
| **Recombinant DNA** | | |
| pBXMCS-2 | Thanbichler et al[27] | MTLS4421 |
| pXGFPC-2 | Thanbichler et al[27] | MTLS4259 |
| pBXMCS-6 | Thanbichler et al[27] | MTLS4423 |
| pNPTS138 | Dickon Alley lab collection | N/A |
| pRVMCS-2 | Thanbichler et al[27] | MTLS4424 |
| pBVMCS-2 | Thanbichler et al[27] | MTLS4418 |
| pBXMCS-2-$P_{xyl}$-$\textit{gafYZ}^{Cc}$ | Gozzi et al[23] | N/A |
| pBXMCS-2-$P_{xyl}$-$\textit{gafYZ}^{CB2}$ | This paper | N/A |
| pBXMCS-2-$P_{xyl}$-$\textit{gafYZ}^{CB13b1a}$ | This paper | N/A |
| pBXMCS-2-$P_{xyl}$-$\textit{gafYZ}^{bNY}$ | This paper | N/A |
| pBXMCS-2-$P_{xyl}$-$\textit{gafYZ}^{FWC26}$ | This paper | N/A |
| pBXMCS-2-$P_{xyl}$-$\textit{gafYZ}^{Cseg}$ | This paper | N/A |
| pBXMCS-2-$P_{xyl}$-$\textit{gafYZ}^{\textit{B. subv.}}$ | This paper | N/A |
| pBXMCS-2-$P_{xyl}$-$\textit{gafYZ}^{CB37}$ | This paper | N/A |
| pBXMCS-2-$P_{xyl}$-*egfp* | This paper | N/A |
| pBXMCS-6-$P_{xyl}$-$\textit{gafYZ}^{Cc}$ | This paper | N/A |
| pNPTS138-CCNA_02899::*tetR* | This paper | N/A |
| pNPTS138::$\Delta\textit{gafYZ}$ | Gozzi et al[23] | N/A |
| pBXMCS-2::$P_{xyl}$-$\textit{gafY}^{Cc}$ | Gozzi et al[23] | N/A |
| pBXMCS-2::$P_{xyl}$-$\textit{gafZ}^{Cc}$ | Gozzi et al[23] | N/A |
| pRVMCS-2::$P_{gafYZ}$-$\textit{gafYZ}^{FWC2}$ | This paper | N/A |
| pBVMCS-2::$P_{gafYZ}$-$\textit{gafYZ}^{FWC2}$ | This paper | N/A |
| pRVMCS-2::$P_{gafYZ}$-$\textit{gafYZ}^{CB4}$ | This paper | N/A |

| | | |
|---|---|---|
| pBVMCS-2::$P_{gafYZ}$-$gafYZ^{\text{CB4}}$ | This paper | N/A |
| pRVMCS-2::$P_{gafYZ}$-$gafYZ^{\text{FWC38}}$ | This paper | N/A |
| pBVMCS-2::$P_{gafYZ}$-$gafYZ^{\text{FWC38}}$ | This paper | N/A |
| pRVMCS-2::$P_{gafYZ}$-$gafYZ^{\text{FWC14}}$ | This paper | N/A |
| pBVMCS-2::$P_{gafYZ}$-$gafYZ^{\text{FWC14}}$ | This paper | N/A |
| pRVMCS-2::$P_{gafYZ}$-$gafYZ^{B.subv.}$ | This paper | N/A |
| pBVMCS-2::$P_{gafYZ}$-$gafYZ^{B.subv.}$ | This paper | N/A |
| pRVMCS-2::$P_{gafYZ}$-$gafYZ^{\text{CB37}}$ | This paper | N/A |
| pBVMCS-2::$P_{gafYZ}$-$gafYZ^{\text{CB37}}$ | This paper | N/A |
| **Software and algorithms** | | |
| Bowtie 2 | Langmead and Salzberg[59] | http://bowtie-bio.sourceforge.net/bowtie2/index.shtml |
| R - Rstudio | version 2023.3.0.386 | https://www.r-project.org/ |
| IGV | Robinson et al[60] | https://igv.org/doc/desktop/ |
| Clinker | Gilchrist and Chooi[56] | https://github.com/gamcil/clinker |
| ImageJ - Fiji | Schinelin et al[64] | https://imagej.net/software/fiji/ |
| Geneious | version 2023.2.1 | http://geneious.com/ |
| Ori-Finder 2022 | Dong et al[58] | https://tubic.org/Ori-Finder2022/public/index.php |
| GTA Hunter | Kogay et al[17] | https://github.com/ecg-lab/GTA-Hunter-v1 |
| Samtools | Li et al[65] | http://samtools.sourceforge.net/ |

**Table S3. Oligonucleotides used in this study**

| Oligonucleotide | Sequence |
| --- | --- |
| **Restriction cloning of $gafYZ^{\text{CB2A}}$ into pBXMCS-2 to make pBXMCS-2::$\text{P}_{xyl}$-$gafYZ^{\text{CB2A}}$** | |
| oNT005 | GATCCATATGCTGGTTCAAGCCCTTGAG |
| oNT006 | GATCGAGCTCTCACGCCATCCGGTAGTGTC |
| **Restriction cloning of $gafYZ^{\text{CB13b1a}}$ into pBXMCS-2 to make pBXMCS-2::$\text{P}_{xyl}$-$gafYZ^{\text{CB13b1a}}$** | |
| oNT005 | GATCCATATGCTGGTTCAAGCCCTTGAG |
| oNT008 | GATCGAGCTCTCAGACCATCCGATAGTGTCGC |
| **Restriction cloning of $gafYZ^{\text{FWC26}}$ into pBXMCS-2 to make pBXMCS-2::$\text{P}_{xyl}$-$gafYZ^{\text{FWC26}}$** | |
| oNT011 | GATCCATATGCACACCAACGAAGACCAC |
| oNT012 | GATCGAGCTCTCAGACCATTCGATAGTGCCGC |
| **Restriction cloning of $gafYZ^{\text{Cseg}}$ into pBXMCS-2 to make pBXMCS-2::$\text{P}_{xyl}$-$gafYZ^{\text{Cseg}}$** | |
| oNT017 | GATCCATATGCTGGTTCAAGCCCTTGAG |
| oNT018 | GATCGAGCTCCTAGATCATCCGATAGTGCCGCG |
| **Restriction cloning of $gafYZ^{B.\ subv.}$ into pBXMCS-2 to make pBXMCS-2::$\text{P}_{xyl}$-$gafYZ^{B.\ subv.}$** | |
| oKRG727 | CAGCAGCATATGCGGAGCGGGTATCG |
| oKRG728 | CAGCAGGAGCTCTCACCCGATCCCGTAGTGC |
| **Restriction cloning of $gafYZ^{\text{CB37}}$ into pBXMCS-2 to make pBXMCS-2::$\text{P}_{xyl}$-$gafYZ^{\text{CB37}}$** | |
| oDZ07 | CAGCAGCATATGCGCGAGCTGGTGG |
| oDZ08 | CAGCAGGAGCTCTCACCTGATGCCGTAGAAATCGG |
| **Restriction cloning of *egfp* into pBXMCS-2 to make pBXMCS-2::$\text{P}_{xyl}$-*egfp*** | |
| oJT38 | AAAAACATATGGTGAGCAAGGGCGAGGAGCT |
| oKG760 | AAAAAGAGCTCttacttgtacagctcgtccatgccga |
| **Restriction cloning of $tet^R$ downstream of CCNA_02899 into pNPTS138 to make pNPTS138::CCNA_02899::$tet^R$** | |
| oKRG646 | CAGCAGCTTAAGCCAGGAGGGCAAGATTGCCTCGG |
| oKRG647 | GGACCGAGAAAGGGTGACGATTGAgtttctcggcctcgccgcgc |
| oKRG648 | TCAATCGTCACCCTTTCTCGGTCC |
| oKRG649 | ATCAGCGATCGGCTCGTTGC |
| oKRG680 | GCAACGAGCCGATCGCTGATCGGCGACACCTTCTCCCGCAAG |
| oKRG681 | CAGCAGGCTAGCGCCGATGCAGGAAAAGTCGGGCC |
| **Inverse PCR primers for linearization of pRVMCS-2** | |
| oDZ208 | TGTGACGGAAGATCACTTCGC |
| oDZ209 | TAATCATGCAGGTGGCTGCTGAAC |
| **Gibson cloning of $\text{P}_{gafYZ}$-$gafYZ^{\text{FWC2}}$ into linearized pRVMCS-2** | |
| oDZ210 | CGAAGTGATCTTCCGTCACACGGGCCGGGTGAAGGC |
| oDZ211 | AGCAGCCACCTGCATGATTATCACGCCATCCGATAGTGCC |
| **Gibson cloning of $\text{P}_{gafYZ}$-$gafYZ^{\text{CB4}}$ into linearized pRVMCS-2** | |

| | |
| --- | --- |
| oDZ212 | CGAAGTGATCTTCCGTCACACGGCGCTCGTCGAGG |
| oDZ213 | AGCAGCCACCTGCATGATTATCAGGCCATGCGATAGTGG |
| **Gibson cloning of $P_{gafYZ}$-$gafYZ^{FWC38}$ into linearized pRVMCS-2** | |
| oDZ214 | CGAAGTGATCTTCCGTCACATGCCACAGCCTGTCCTG |
| oDZ215 | AGCAGCCACCTGCATGATTATCAGCCGAGGCCGTAGTG |
| **Gibson cloning of $P_{gafYZ}$-$gafYZ^{FWC14}$ into linearized pRVMCS-2** | |
| oDZ216 | CGAAGTGATCTTCCGTCACATCATGCCCCTCCAGGC |
| oDZ217 | AGCAGCCACCTGCATGATTATCACCCCGCGAGCCG |
| **Gibson cloning of $P_{gafYZ}$-$gafYZ^{B.\ subv.}$ into linearized pRVMCS-2** | |
| oDZ218 | CGAAGTGATCTTCCGTCACATCGAGCCCCTCCAGGCTAAG |
| oDZ219 | AGCAGCCACCTGCATGATTATCACCCGATCCCGTAGTGC |
| **Gibson cloning of $P_{gafYZ}$-$gafYZ^{CB37}$ (including unannotated putative *gafY*) into linearized pRVMCS-2** | |
| oDZ220 | CGAAGTGATCTTCCGTCACAAGACCGGACAGTCGACTCC |
| oDZ221 | AGCAGCCACCTGCATGATTATCACCTGATGCCGTAGAAATCG |
| **Inverse PCR primers for linearization of pBVMCS-2** | |
| oDZ170 | TCACAAACGGCATGATGAACCTGAATCG |
| oDZ171 | CACGATGCGAGGAAACGCATATG |
| **Gibson cloning of $P_{gafYZ}$-$gafYZ^{FWC2}$ into linearized pBVMCS-2** | |
| oDZ240 | TGCGTTTCCTCGCATCGTGGCGGGCCGGGTGAAGGC |
| oDZ241 | GTTCATCATGCCGTTTGTGATCACGCCATCCGATAGTGCC |
| **Gibson cloning of $P_{gafYZ}$-$gafYZ^{CB4}$ into linearized pBVMCS-2** | |
| oDZ242 | TGCGTTTCCTCGCATCGTGGGGCGCTCGTCGAGGC |
| oDZ243 | GTTCATCATGCCGTTTGTGATCAGGCCATGCGATAGTGG |
| **Gibson cloning of $P_{gafYZ}$-$gafYZ^{FWC38}$ into linearized pBVMCS-2** | |
| oDZ244 | TGCGTTTCCTCGCATCGTGGTGCCACAGCCTGTCCTG |
| oDZ245 | GTTCATCATGCCGTTTGTGATCAGCCGAGGCCGTAGTG |
| **Gibson cloning of $P_{gafYZ}$-$gafYZ^{FWC14}$ into linearized pBVMCS-2** | |
| oDZ246 | TGCGTTTCCTCGCATCGTGGTCATGCCCCTCCAGGC |
| oDZ247 | GTTCATCATGCCGTTTGTGATCACCCCGCGAGCCG |
| **Gibson cloning of $P_{gafYZ}$-$gafYZ^{B.\ subv.}$ into linearized pBVMCS-2** | |
| oDZ248 | TGCGTTTCCTCGCATCGTGGTCGAGCCCCTCCAGGCTAAG |
| oDZ249 | GTTCATCATGCCGTTTGTGATCACCCGATCCCGTAGTGC |
| **Gibson Cloning of $P_{gafYZ}$-$gafYZ^{CB37}$ (including unannotated putative *gafY*) into linearized pBVMCS-2** | |
| oDZ250 | TGCGTTTCCTCGCATCGTGGAGACCGGACAGTCGACTCC |
| oDZ251 | GTTCATCATGCCGTTTGTGATCACCTGATGCCGTAGAAATCG |
